# Evolution of population bottleneck in symbiosis

**DOI:** 10.64898/2026.12.04.771272

**Authors:** Tomoya Maeda, Ryuichi Koga, Minoru Moriyama, Atsushi Shibai, Hazuki Kotani, Yuichi Wakamoto, Chikara Furusawa, Takema Fukatsu

## Abstract

Vertically transmitted symbionts repeatedly pass through population bottlenecks that can intensify genetic drift and shape the evolution of host–microbe mutualisms. Yet the effective size of these bottlenecks is rarely measured directly, because cell numbers do not reveal which bacterial lineages establish, proliferate and reach the next host generation. Here we show that, using a chromosomal DNA barcoding technology and an insect–bacterium experimental symbiotic system, while bacteria inoculated to newborns experience severe bottlenecks during host colonization, mutualistic evolution markedly relaxes the effective bottleneck. A nonsymbiotic ancestral *Escherichia coli* strain typically established from only one or a few lineages, whereas independently evolved mutualistic *E. coli* strains established from tens to hundreds, despite large inoculum sizes (∼10^4^) and peak symbiont loads (∼10^9^). Spatial barcode profiling further revealed a cryptic bottleneck within the host, where bacterial diversity reduced as symbionts migrated into newly formed posterior crypts specialized for transmission to eggs. A barcoded native *Pantoea* symbiont showed parallel population genetic dynamics, supporting the relevance of these processes to natural symbiosis. These findings resolve vertical transmission into an evolvable sequence of demographic checkpoints rather than a single reduction in symbiont abundance, linking mutualistic evolution to the population genetic architecture of symbiont inheritance.

## Introduction

Microbial symbioses are ubiquitous in nature and have profoundly influenced the ecology and evolution of life^1–3^. Particularly intimate interactions occur in obligate symbioses, where hosts and symbionts have become so interdependent that neither partner can persist in the absence of the other^4–6^. These associations are typically maintained through vertical transmission from parent to offspring. A key feature of vertical transmission is that only a small fraction of the parental symbiont population is passed to the next generation through eggs, embryos or newborns. Consequently, vertically transmitted symbionts repeatedly experience severe population bottlenecks across generations^7,8^. Population bottlenecks are sharp and temporary drops in organismal population size, which drastically reduce effective population size and thereby influence the strength of genetic drift with major consequences for genetic diversity and evolution^9,10^. The effective population sizes of vertically transmitted symbionts are expected to be very small, which has been argued in the context of degenerative evolutionary trends widely observed among diverse symbiont genomes and functions driven by accumulated deleterious mutations and gene losses^10–13^.

Population bottlenecks, and the reduced effective population sizes that emerge from them, are therefore central to our understanding of symbiont evolution. Yet, despite their fundamental importance, the evolutionary dynamics and consequences of these bottlenecks have been poorly characterized empirically, because accurately quantifying bottleneck size is itself a major challenge. Previous studies have estimated symbiont inoculum sizes using microscopy, microbial quantification combined with experimental manipulation, and existing genetic polymorphism^14–20^, but these approaches provide only static snapshots of symbiont abundance and may not faithfully capture the realized population bottleneck during inter-generational transmission. In the process of vertical transmission, the inoculum microbial cells are dividing and/or dying in a dynamic manner, and only a fraction of the inoculum population can finally establish infection in the host’s symbiotic organ, which inevitably results in estimation of an apparent population size rather than the real effective population size of the transmitted symbiont cells.

In this study, by leveraging two recent technological breakthroughs, we successfully quantified the magnitude and evolutionary dynamics of population bottlenecks during vertical symbiont transmission at an unprecedented level of resolution. The first breakthrough was a chromosomal barcoding technology developed for the model bacterium *Escherichia coli*, which enables the simultaneous tracking of millions of bacterial lineages^21^. The second was the development of an experimental insect–*E. coli* symbiotic system, in which rapidly evolving *E. coli* populations are substituted for the native symbiont of the stinkbug *Plautia stali* and allowed to evolve into insect symbionts^22–24^. Using these approaches, we demonstrated that the effective population size during host infection changes dramatically following the evolution of mutualism. Furthermore, we successfully introduced barcode labels into a native symbiont of *P. stali*, enabling estimation of key population genetic parameters regarding the establishment, maintenance and transmission in a naturally-evolved symbiosis.

## RESULTS

### Acquisition of bacterial cells by newborn nymphs

Figure 1a summarizes the experimental design. In order to investigate how spatial and temporal population genetic structures of symbiotic *E. coli* strains during vertical transmission through host generations of *P. stali* have changed before and after the evolution of mutualism, the following *E. coli* strains were labelled with approximately 56,000–65,000 unique DNA barcodes per 2 x 10^8^ bacterial cells inserted at a specific genomic locus using a Tn7 transposon system^21^. The ancestral nonsymbiotic *E. coli* strain Δ*mutS* (hereafter designated as **Anc**) is before the evolution of mutualism. The symbiotic *E. coli* strain CmL05G13 (hereafter **CmL**) is after the evolution of mutualism, which was obtained by passaging Anc for 13 host generations and selected for improved adult body color^22^. The symbiotic *E. coli* strain GmL07G12 (hereafter **GmL**) is after the evolution of mutualism, which was obtained by passaging Anc for 12 host generations and selected for improved growth speed^22^. Each of the barcode-labelled *E. coli* libraries was diluted with water to 2.0 x 10^7^ cells per mL and given to symbiont-free and water-deprived first-instar nymphs for 3 h via a soaked cotton pad. Note that the nymphs finished sucking water within 3 h (Fig. S1a). Each nymph ingested around 0.5 μl of water on average (Fig. S1b, c), which was estimated to contain approximately 10^4^ bacterial cells (Fig. S1c). Quantitative PCR detected around 10^4^ bacterial gene copies per nymph (Fig. 1b). These results indicated that the newborn nymphs consistently acquire about 10^4^ *E. coli* cells from the bacterial inoculum.

**Fig. 1.**
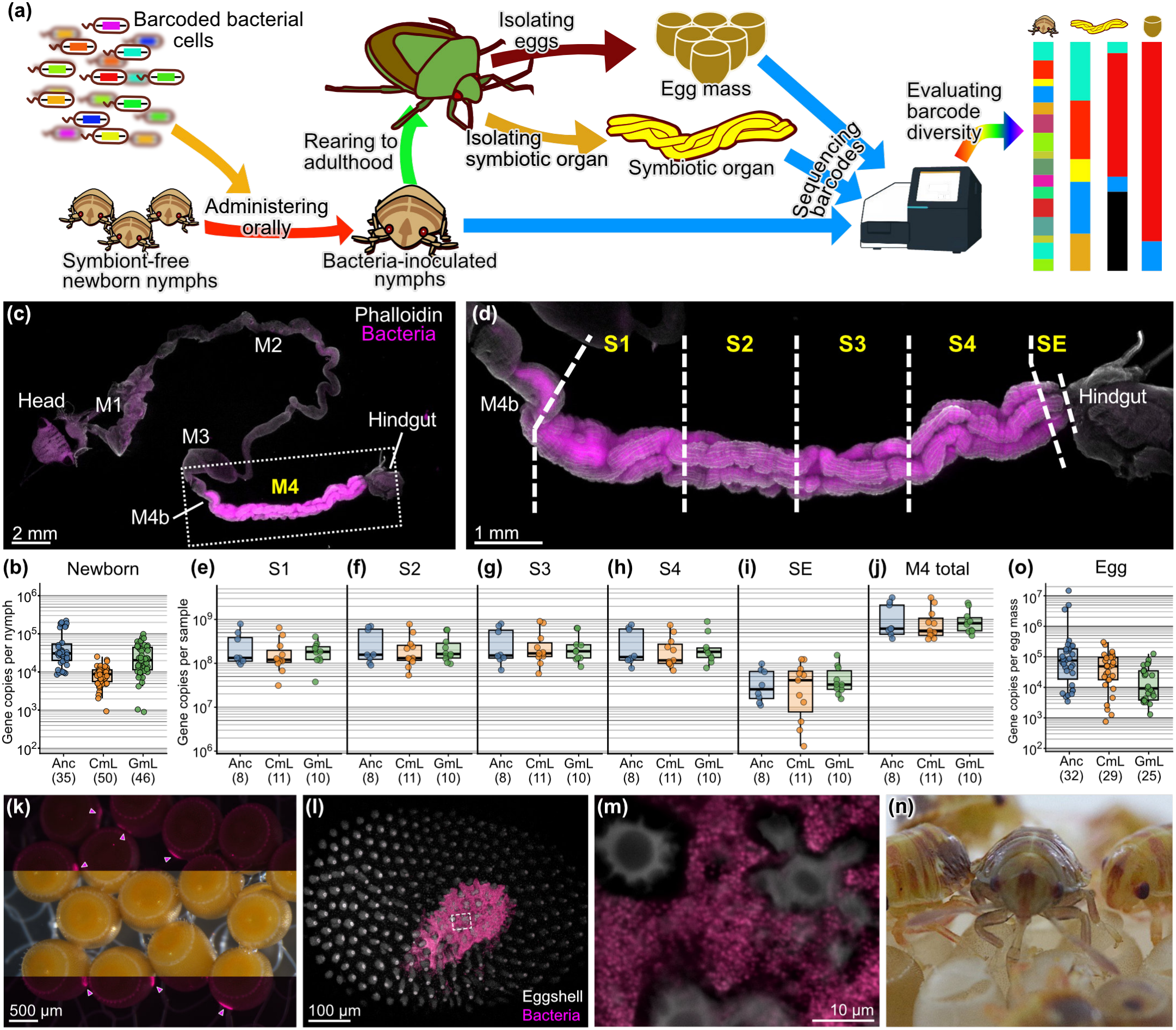
Experimental design and population dynamics of nonsymbiotic and symbiotic *E. coli* strains in *P. stali*. (**a**) Experimental flow of inoculation, detection and analysis of DNA-barcoded *E. coli* in *P. stali*. (**b**) Bacterial titers of the pre-evolution nonsymbiotic strain Anc and the post-evolution symbiotic strains CmL and GmL in newborn nymphs 3 h after inoculation. (**c**) Dissected alimentary tract of an adult female infected with CmL. Morphologically defined midgut regions (M1, M2, M3, M4b and M4) are as described^30^, of which M4 is the symbiotic organ specialized for hosting bacteria. (**d**) Enlarged image of the M4 symbiotic organ. S1, S2, S3, S4 and SE show dissected sections of the symbiotic organ. (**e–j**) Bacterial titers of Anc, CmL and GmL in the dissected sections S1 (**e**), S2 (**f**), S3 (**g**), S4 (**h**), SE (**i**) and total (**j**), respectively. (**k**) Eggs laid by *E. coli*-inoculated *P. stali*. Arrowheads in the dark areas show bacterial signals on the eggshell. (**l**) Enlarged image of bacterial signals on the eggshell. (**m**) Higher magnification image of the boxed region in (**l**), showing bacterial cells smeared on the eggshell. (**n**) Newborn nymphs of *P. stali* sucking the bacterial cells from the eggshell. (**o**) Bacterial titers of Anc, CmL and GmL per egg mass. In (**b**), (**e**)–(**j)** and (**o**), bacterial titers are in terms of *nptII* gene copies per sample.

### Establishment and proliferation of bacterial cells in host symbiotic organ

The *E. coli*-inoculated nymphs were reared with sufficient food and water until they reached adulthood or died. Here it should be noted that, while the pre-evolution Anc infection supports around 10% or less adult emergence, the post-evolution CmL or GmL infection enables over 50% adult emergence^22^. Each emerged adult female was mated with an adult male and allowed to lay eggs, after which the midgut symbiotic organ (M4) was dissected into five regions (S1, S2, S3, S4, and SE), with S1 representing the anteriormost region and SE the posteriormost region (Fig. 1c, d). Quantitative PCR detected large symbiont populations throughout the midgut M4 region, accounting for around 10^9^ *E. coli* cells in the whole symbiotic organ (Fig. 1e–j), which demonstrated that the initial 10^4^ bacterial population proliferated by 10^5^ times to 10^9^ during the postembryonic development of *P. stali*.

### Vertical transmission of bacterial cells to offspring

When laying eggs, adult females of *P. stali* smear a bacteria-containing excretion onto eggshell, and newborn nymphs exploit the egg surface to acquire the symbiotic bacteria^22,25,26^ (Fig. 1k-n). The *E. coli*-inoculated adult females deposited about 10^5^ bacterial cells on each egg mass (Fig. 1o). Considering that each egg mass of *P. stali* consists of 10–14 eggs, roughly 10^4^ bacterial cells are passed to each egg from the maternal symbiont pool of around 10^9^ bacterial cells, indicating strong population bottleneck at the order of 10^-5^ upon symbiont transmission to the next generation of *P. stali*.

### DNA barcoding uncovers hidden genetic structures of symbiotic bacteria during colonization, proliferation and vertical transmission across host life stages

These results obtained by bacterial counting and quantitative PCR showed that the population dynamics of the evolutionary *E. coli* strains, Anc, CmL and GmL, during the life cycle of the host insect look largely the same – initial 10^4^ bacterial cells acquired by newborn nymphs proliferate during the postembryonic development to 10^9^, which is followed by bottleneck at the order of 10^-5^ upon vertical transmission to eggs, with 10^4^ bacterial cells passed to the next generation nymph. However, as an effective population size of symbiotic bacteria passed to the next host generation, 10^4^ bacterial cells seem sufficiently large to counter the fixation of deleterious mutations presumably underpinning degenerative symbiont evolution^9–13^. Does it represent the actual effective population size of the vertically transmitted bacteria? Is the actual effective population size the same or different before and after the evolution of mutualism? These important population genetic aspects, which previous studies could not explore^14–20^, can be addressed by our DNA barcoding approaches, which uncovered hidden population genetic structures that are markedly different between and within the evolutionary *E. coli* strains across life stages of the host insect. The inoculated newborn nymphs, the dissected midgut symbiotic regions from adult insects, and the egg masses produced by the adult insects were individually subjected to DNA extraction, PCR amplification of barcode sequences, and high-throughput sequencing to estimate the diversity and abundance of existing *E. coli* clones represented by barcode sequences.

### Initial barcode diversity acquired by newborn nymphs

Our library construction yielded barcoded populations labelled with 6.5 × 10^4^, 6.5 × 10^4^ and 5.6 × 10^4^ unique barcodes for Anc, CmL and GmL, respectively (Table S1). Given that each nymph ingested bacterial cells at the order of 10^4^, about 8,600–8,800 barcode types are theoretically expected per nymph for each of the three strains (Table S1). Three hours after inoculation, the median number of barcode types recovered was 5,357 for Anc, 1,008 for CmL and 6,225 for GmL, with wide variation among individuals (Fig. S2), which uncovered reduced barcode diversity for the *E. coli* strains, strongly for CmL and moderately for Anc and GmL, immediately after nymphal ingestion. Accordingly, CFU assay showed significantly reduced number of viable cells after nymphal ingestion for CmL (Fig. S1d). These results suggested that the initial response to the new host environment differs among the strains, CmL being particularly vulnerable and promptly inactivated within the host intestine.

### Minimal effective population size of nonsymbiotic Anc *E. coli* established after nymphal acquisition

When Anc was inoculated to aseptic nymphs of *P. stali*, the host insects suffered low adult emergence rate (< 10%), small body size, and dark body color^22–24,27–29^ (Fig. 2a). DNA barcoding revealed that, strikingly, only one or a few barcodes were detected in the symbiotic organ of the emerging adult insects (Fig. 2b, c; Fig. S3). These patterns indicated that essentially a single bacterial cell established symbiosis in the Anc-inoculated insects, uncovering a very strong population bottleneck upon vertical transmission and an effective population size as small as 1, which plausibly reflects low symbiotic capability of the nonsymbiotic *E. coli* before the evolution of mutualism.

**Fig. 2.**
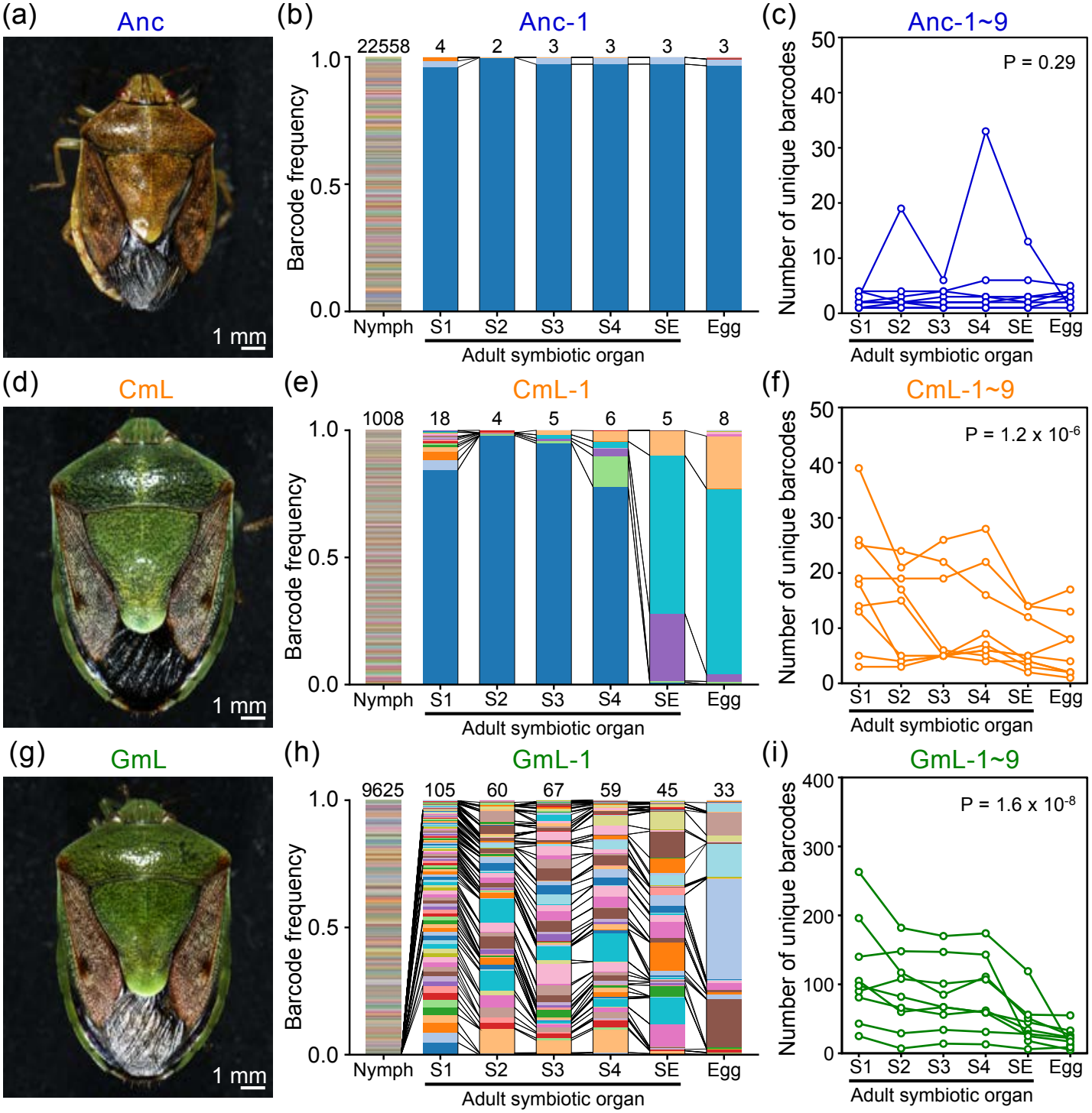
Spatio-temporal population genetic structure of nonsymbiotic and symbiotic *E. coli* strains in *P. stali*. (**a–c**) Pre-evolution non-symbiotic *E. coli* strain Anc. (**d–f**) Post-evolution symbiotic *E. coli* strain CmL. (**g–i**) Post-evolution symbiotic *E. coli* strain GmL. (**a**, **d, g**) External appearance of adult insects. (**b, e, h**) DNA barcode types and frequencies detected from an inoculated newborn nymph, those detected from midgut symbiotic regions of an adult female, and those detected from an egg mass laid by the adult female. Each bar shows the barcodes exceeding a relative frequency of 0.01% in at least one sample of that individual, stacked in the order of their frequency in S1 and, for ties, in the following regions. All detected barcodes are shown for the newborn nymph. Lines connect the same barcode between adjacent samples and are drawn for barcodes exceeding 0.1% in at least one of the two. The number above each bar is the number of barcodes exceeding 0.1%, and the number of all detected barcodes for the newborn nymph. Here the data of representative individuals, Anc-1, CmL-1 and GmL-1, are shown, whereas all data are displayed in Figs. S3–S5. (**c, f, i**) DNA barcode types detected from midgut symbiotic regions of adult females and those detected from egg masses laid by the adult females. The data from different regions of the same individual are connected by lines (n = 9 individuals each). *P* values are for the effect of the position of the midgut region (S1 to SE) on the number of barcodes, tested with a linear mixed model in which the position of the region was a fixed effect and the individual a random intercept.

### Increased effective population size of symbiotic CmL *E. coli* established after nymphal acquisition

When CmL was inoculated to aseptic nymphs of *P. stali*, the host insects exhibited high adult emergence rate (> 50%) and greenish body color^22,23,29^ (Fig. 2d). DNA barcoding revealed that 5–39 barcoded bacterial genotypes, at the order of 10^1^, were detected from the symbiotic organ of the emerging adult insects (Fig. 2e, f; Fig. S4). These patterns indicated that dozens of bacterial cells established symbiosis in the CmL-inoculated insects, uncovering attenuated population bottleneck upon vertical transmission, which plausibly reflects improved symbiotic capability of the *E. coli* strain after the evolution of mutualism.

### Increased effective population size of symbiotic GmL *E. coli* established after nymphal acquisition

When GmL was inoculated to aseptic newborn nymphs of *P. stali*, the host insects also exhibited high adult emergence rate (> 50%) and greenish body color^22^ (Fig. 2g). DNA barcoding revealed that 25–263 barcoded bacterial genotypes, at the order of 10^2^, were detected from the symbiotic organ of the emerging adult insects (Fig. 2h, i; Fig. S5). These patterns indicated that more than a hundred bacterial cells established symbiosis in the GmL-inoculated insects, uncovering attenuated population bottleneck upon vertical transmission, which plausibly reflects improved symbiotic capability of the *E. coli* strain after the evolution of mutualism.

### Spatial decline of symbiotic *E. coli* diversity across host symbiotic organ

When the diversity of detected DNA barcodes was inspected across antero-posterior regions of the symbiotic organ dissected from the CmL- and GmL-inoculated adult insects, the following patterns were observed: (i) the number of detected barcodes was usually maximal in the anteriormost symbiotic region S1; (ii) the number of detected barcodes tended to decrease toward the posterior symbiotic regions S2, S3 and S4; and (iii) the number of detected barcodes tended to drop conspicuously at the posteriormost symbiotic region SE (Fig. 2e, f, h, i; Figs. S4–S6). We speculate that these patterns plausibly reflect the infection process in the inoculated insects in which orally ingested bacterial cells first arrive in the S1 region and subsequently reach the S2–S4 regions under a density gradient, where they start proliferation and fill up the crypt cavities of the symbiotic organ.

### Intra-host population bottleneck due to newly formed host organ for vertical symbiont transmission

Why does the barcode diversity remarkably decrease in the posteriormost region SE? Our detailed observation of the developmental process of the host symbiotic organ uncovered the reason. The posterior midgut region of *P. stali* and allied stinkbugs is differentiated into a symbiotic organ, on which numerous crypts are arranged in four rows and the crypt cavities host the symbiotic bacteria^30–32^. Notably, the posteriormost 3-5 crypts per row of female stinkbugs are morphologically differentiated, full of mucous secretion, and specialized for vertical symbiont transmission by discharging bacteria-containing excretion onto eggshell upon oviposition^26,33^ (see Fig. 1c, d, k–n). Our histological observations demonstrated that (i) at the beginning of fifth (= last) nymphal instar, the end crypts were not evident, (ii) during the fifth nymphal instar, new crypts were formed at the posterior end of the symbiotic organ, (iii) in the process of new crypt formation, the symbiotic bacteria probably migrated from pre-existing neighboring crypts to the newly formed crypts, and (iv) at the adult stage, the end crypts are full of symbiont-containing secretion and ready for symbiont transmission to eggs (Fig. 3; Figs. S7–S9). These observations strongly suggested that the remarkable reduction of the bacterial diversity at the posteriormost symbiotic region SE is ascribed to symbiont population bottleneck associated with the newly formed host’s transmission organ and local bacterial migration to the new symbiotic niche.

**Fig. 3.**
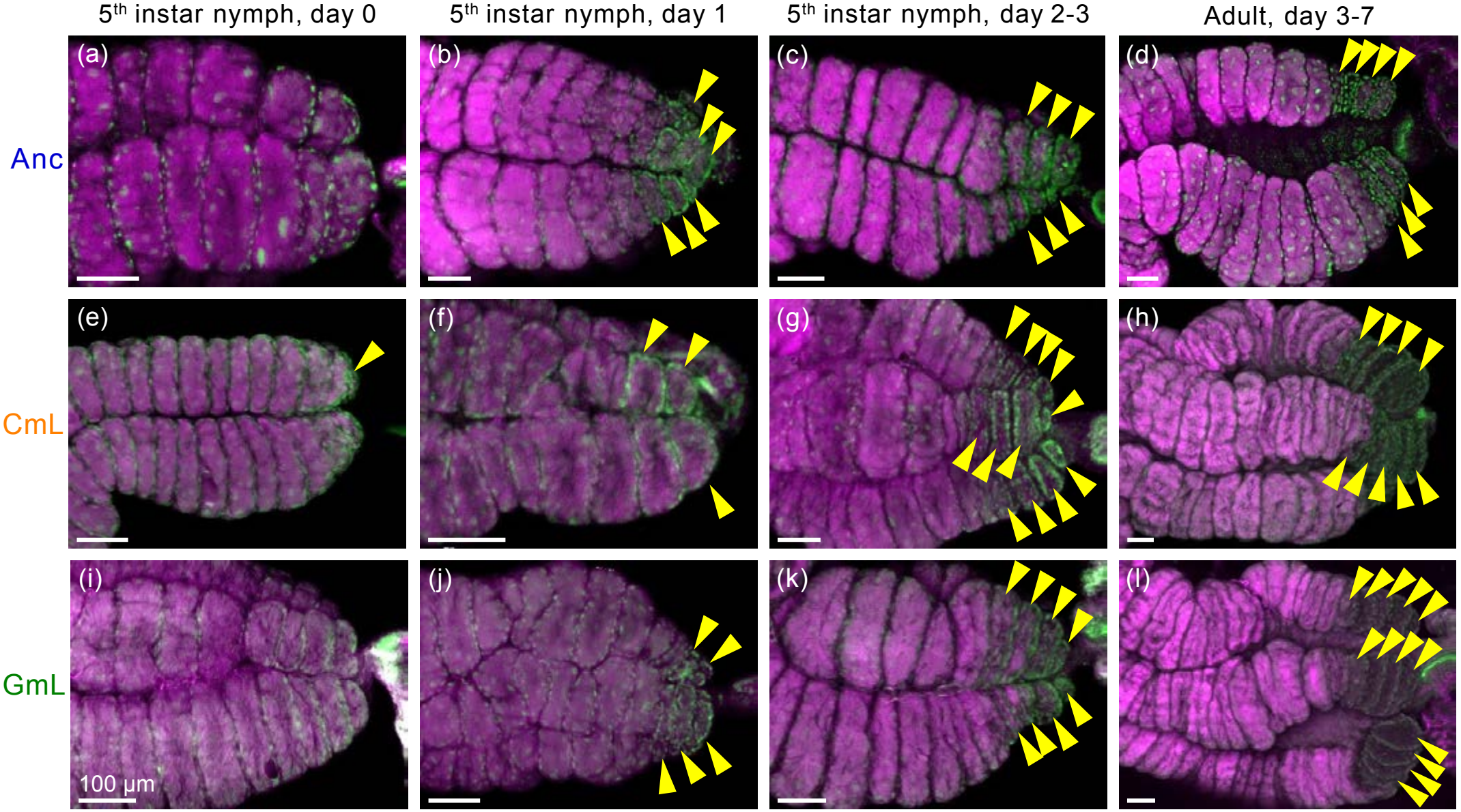
Formation process of posterior end crypts for vertical symbiont transmission in the symbiotic organ of *P. stali* infected with nonsymbiotic and symbiotic *E. coli* strains. (a–d) Pre-evolution non-symbiotic *E. coli* strain Anc. (e–h) Post-evolution symbiotic *E. coli* strain CmL. (i-l) Post-evolution symbiotic *E. coli* strain GmL. (a, e, i) Fifth instar nymph, day 0. (b, f, j) Fifth instar nymph, day 1. (c, g, k) Fifth instar nymph, day 2–3. (d, h, l) Adult, day 3–7. Arrowheads indicate newly formed end crypts. Scale bars show 100 μm. Nuclei are shown in green and bacteria in magenta.

### Final, but ineffective, population bottleneck upon vertical symbiont transmission via egg smearing

DNA barcoding revealed that, in both CmL- and GmL-infected adult insects, the barcode profiles exhibited low diversity and similar composition between the midgut SE region and the eggs (Fig. 2e, f, h, i; Figs. S4–S6), which confirmed that the content of the newly formed crypts is excreted and smeared onto the eggs for vertical symbiont transmission. Notably, the census population bottleneck at the mother-offspring symbiont transmission, from 10^7^ bacterial population in SE to 10^4^ bacterial cells passed to each egg, did not entail marked reduction in the barcode diversity, which uncovered that the critical population bottleneck occurs in earlier internal processes, including the symbiont migration to the newly formed crypts, rather than in the process of final bacterial excretion from the end crypts to the eggs.

### Generation of DNA barcoded native symbiont

In this way, we elucidated the population genetic structures during the infection process of the nonsymbiotic and symbiotic *E. coli* strains before and after the evolution of mutualism. Here it should be noted, however, that this is an artificial symbiotic system wherein *E. coli* is originally a free-living bacterium unrelated to *P. stali*. Are our findings obtained with the model bacterium *E. coli* also applicable to native symbiotic bacteria of *P. stali* that are found in natural host populations and essential for growth and survival of the host insect? To address this fundamental question, we attempted to apply the DNA barcoding technique to a natural symbiont *Pantoea* sp. D (hereafter **SymD**), which is found in southwestern island populations of *P. stali*, cultivable and genetically manipulatable, and essential for growth, survival and reproduction of the host insect^23,25,29^. Essentially following the method developed for *E. coli*^21^, we tried to generate a DNA-barcoded library of SymD, and finally established a library labelled with approximately 3.5 x 10^4^ unique barcodes per 2 x 10^8^ bacterial cells.

### Establishment, proliferation, and vertical transmission of native symbiont cells

When the barcoded SymD library was diluted and given to aseptic newborn nymphs of *P. stali*, the nymphs acquired around 10^4^ bacterial cells as observed with the barcoded *E. coli* strains Anc, CmL and GmL (Figs. S1b, c and S10a). After being fed with the barcoded SymD library, the nymphs contained a median of 4,500 barcode types (Fig. S2). The adult symbiotic organ populated by the native symbiont (Fig. S10b, c) exhibited SymD titers at the order of 10^8^ (Fig. S10d–i). The SymD-inoculated adult females deposited about 10^5^ bacterial cells onto each egg mass, which was equivalent to around 10^4^ bacterial cells per offspring, as observed with the *E. coli*-inoculated adult females (Fig. S10j). Taken together, these results showed that the population dynamics of the native SymD symbiont in the host insect life cycle is as follows – initial 10^4^ bacterial cells acquired by newborn nymphs proliferate during the postembryonic development to 10^8^, which is followed by bottleneck at the order of 10^-4^ upon vertical transmission to eggs, with 10^4^ bacterial cells passed to each next generation nymph.

### Native symbiont shows population genetic structures parallel to symbiotic *E. coli*

When the barcoded SymD was inoculated to aseptic newborn nymphs of *P. stali*, the host insects exhibited high adult emergence rate (60–90%), large body size, and green body color^23,25,29^ (Fig. 4a). DNA barcoding revealed that 88–287 barcoded bacterial genotypes, at the order of 10^2^, were detected from the symbiotic organ of the emerging adult insects (Fig. 4b, c; Fig. S11). When the diversity of detected DNA barcodes was inspected across antero-posterior regions of the symbiotic organ dissected from the SymD-inoculated adult insects, the observed patterns were similar to those with the evolved symbiotic *E. coli* strains: (i) the number of detected barcodes was maximal in the anteriormost symbiotic region S1, (ii) the number of detected barcodes tended to decrease toward the posterior symbiotic regions S2, S3 and S4, and (iii) the number of detected barcodes tended to drop conspicuously at the posteriormost symbiotic region SE (Fig. 4b, c; Fig. S11). The addition of the end crypts and the symbiont colonization to the new symbiotic niche were also observed during the fifth nymphal instar stage of female insects (Fig. 4d-g; Fig. S12). These results confirmed that the population genetic structures of the artificial symbiotic *E. coli* strains observed in this study substantially reflect those of the native bacterial symbiont of *P. stali*.

**Fig. 4.**
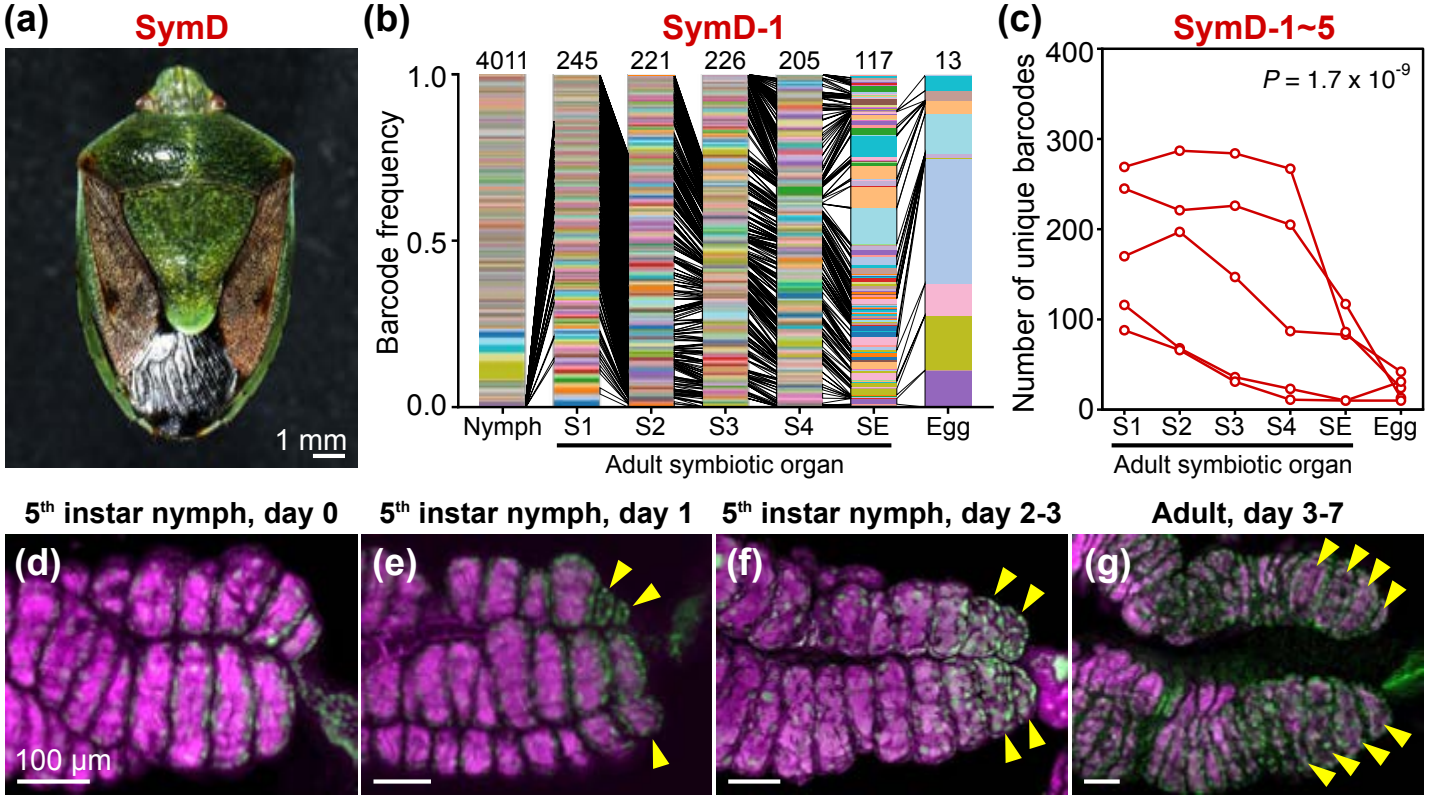
Spatio-temporal population genetic structure of a native symbiont *Pantoea* sp. D (SymD) and formation process of posterior end crypts for vertical symbiont transmission in the symbiotic organ of *P. stali*. (a) External appearance of an adult insect. (b) DNA barcode types and frequencies detected from an inoculated newborn nymph, those detected from midgut symbiotic regions of an adult female, and those detected from an egg mass laid by the adult female. This result represents SymD-1. All the data are shown in Fig. S11. (c) DNA barcode types detected from midgut symbiotic regions of adult females and those detected from egg masses laid by the adult females. The data from different regions of the same individual are connected by lines (n = 5 individuals). The *P* value is for the effect of the position of the midgut region (S1 to SE) on the number of barcodes, tested with a linear mixed model in which the position of the region was a fixed effect and the individual a random intercept. (d–g) Formation process of posterior end crypts for vertical symbiont transmission in the symbiotic organ from fifth nymphal instar to adult of *P. stali*. (d) Fifth instar nymph, day 0. (e) Fifth instar nymph, day 1. (f) Fifth instar nymph, day 2–3. (g) Adult, day 3–7. Arrowheads indicate newly formed end crypts. Scale bars show 100 μm. Nuclei are shown in green and bacteria in magenta.

### Effective symbiont population sizes are far smaller than census population sizes

We directly quantified the effective population size of vertically transmitted symbionts, a parameter expected to govern symbiont evolution but rarely measured empirically. Although approximately 10^4^ cells were acquired initially and symbiont populations subsequently expanded to as many as 10^8^–10^9^ cells, the populations that founded persistent infection comprised only one or a few lineages for the ancestral nonsymbiotic *E. coli* strain, tens to hundreds for the evolved mutualistic *E. coli* strains, and hundreds for the native *Pantoea* symbiont. Thus, census cell numbers substantially overestimate the number of lineages that contribute to subsequent symbiont populations, revealing the severe population bottleneck during the host life cycle, especially during the early nymphal stage (Fig. 5a–d).

**Fig. 5.**
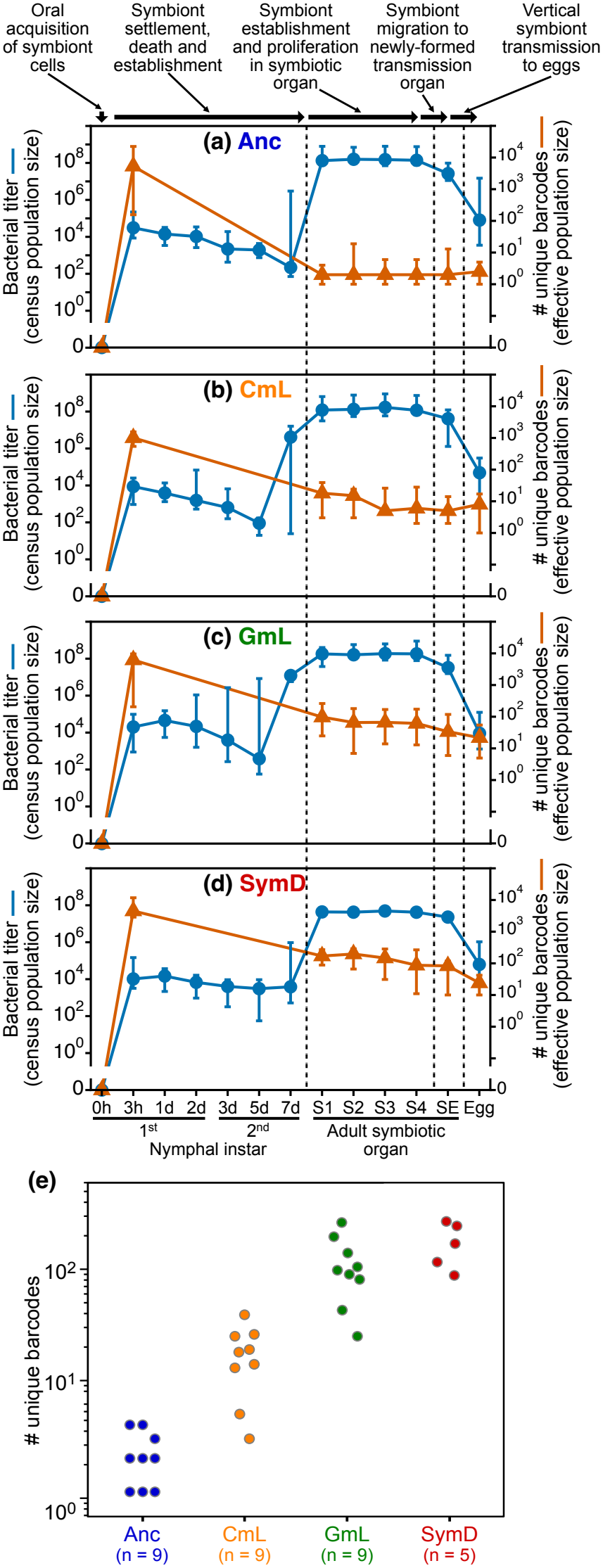
Census and effective population sizes of nonsymbiotic and symbiotic *E. coli* strains and a native symbiont *Pantoea* sp. D in the life cycle of *P. stali*. (a) Pre-evolution non-symbiotic *E. coli* strain Anc. (b) Post-evolution symbiotic *E. coli* strain CmL. (c) Post-evolution symbiotic *E. coli* strain GmL. (d) Native *Pantoea* symbiont SymD. In (a)–(d), blue line charts show census population sizes (bacterial gene copies as bacterial titer; vertical axis left) whereas red line charts show estimated effective population sizes (number of unique barcodes; vertical axis right). (e) Comparison of effective population sizes of Anc, CmL, GmL and SymD that established infection in the host symbiotic organ. Numbers of unique barcodes detected in S1 section of the symbiotic organ were plotted. Note that as the experimental *E. coli* strains evolved toward mutualism, their effective population sizes that established in the host symbiotic organ increased and approached the level of the native symbiont.

### Mutualistic evolution relaxes colonization bottleneck

The experimental insect–*E. coli* system further allowed us to observe how effective population size changes during the evolution of mutualism. Independently evolved mutualistic strains founded infections with substantially more lineages than their nonsymbiotic ancestor, approaching the diversity retained by the native symbiont (Fig. 5e). Host adaptation can therefore relax the colonization bottleneck itself. Bottlenecks do not merely constrain symbiont evolution – evolutionary change in the symbiont can, in turn, reshape bottleneck strength, creating feedback between demographic filtering and adaptation.

### Early symbiont filtering determines the success or failure of symbiosis

These observations indicated that the severe reduction in effective symbiont population size occurs primarily during early nymphal stages, in addition to bottlenecks associated with migration into the transmission organ in final instar nymphs and egg surface smearing by adults of *P. stali*. Quantitative PCR and colony counting assays of early instar nymphs revealed distinct patterns of symbiont survival and proliferation. Following inoculation with the nonsymbiotic *E. coli* strain Anc, no culturable bacteria were detected in a substantial proportion of nymphs homogenized and plated from day 1 onwards. By day 7, only one of 15 nymphs retained a culturable bacterial population (Fig. S13a, b). These patterns account for the effective population size of as few as one observed for the nonsymbiotic *E. coli* (see Fig. 2b, c; Fig. S3) and indicate that a severe bottleneck occurs during initial bacterial establishment. Following inoculation with the symbiotic *E. coli* strain CmL, no culturable bacteria were detected in some nymphs as early as 2 h after inoculation. Strikingly, culturable bacteria were almost undetectable by day 5, but high bacterial loads recovered in approximately half of the nymphs examined on day 7 (Fig. S13c, d). By contrast, following inoculation with the other symbiotic *E. coli* strain GmL, some nymphs yielded no culturable bacteria from 3 h onwards, whereas others maintained high culturable bacterial loads (Fig. S13e, f). These patterns are consistent with the lower initial bacterial titer and barcode diversity observed for CmL (see Fig. 1b; Figs. S1d and S2) and account for the difference in bottleneck severity between CmL and GmL (Fig. 2; Fig. 5), suggesting that these independently evolved symbiotic *E. coli* strains have acquired distinct within-host population dynamics. In nymphs inoculated with the native symbiont SymD, the initial decline in culturable bacterial abundance was less conspicuous (Fig. S13g, h), plausibly reflecting its adaptation to the within-host symbiotic environment. Together, these observations reveal that early symbiont filtering within the host intestine determines the success or failure of symbiosis and may underlie both symbiont population bottlenecks and mutualistic phenotypes.

### A serial bottleneck model of symbiosis

Our results recast vertical transmission as a sequence of demographic filters rather than a single reduction at transfer between generations. Classical treatments often infer bottleneck strength from the number of cells transmitted to offspring^9,10^. Barcode trajectories instead revealed substantial lineage loss during host entry, colonization to the symbiotic organ, and migration into transmission-associated crypts, before bacteria were transmitted to eggs. We therefore propose a serial bottleneck model of symbiosis, in which successive restrictions act during colonization, organ-specific establishment, migration and intergenerational transfer (Fig. 6). Population abundance may recover through proliferation after each restriction, but eliminated lineages cannot, causing diversity to decline cumulatively across the host life cycle.

**Fig. 6.**
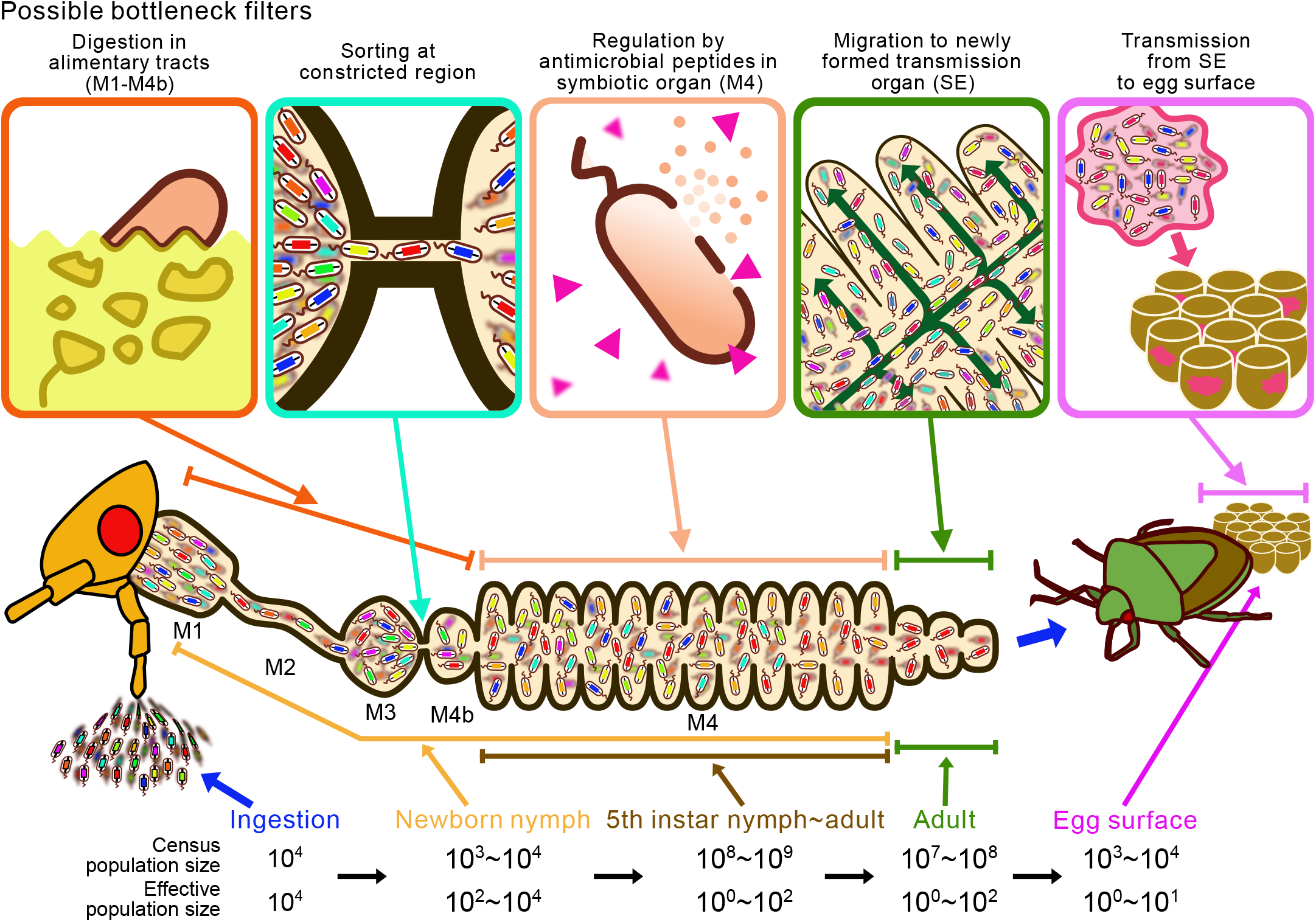
A serial bottleneck model of symbiosis in the midgut symbiotic organ of *P. stali*.

### Evolutionary consequences and mechanisms of serial bottlenecks

This framework has direct implications for symbiont evolution. The strength of genetic drift should reflect the combined effects of demographic filters operating throughout the host life cycle, rather than maternal transmission alone. Genome reduction, accelerated sequence evolution and the accumulation of deleterious mutations in vertically transmitted symbionts^11–13^ may therefore result from the cumulative effects of multiple bottlenecks. Transmission organs may likewise function not merely as conduits but as lineage-sorting structures that determine which genotypes reach the next generation. In *P. stali*, we identified at least two major bottlenecks: initial establishment in the nymphal symbiotic organ and subsequent migration into newly formed, female-specific transmission crypts. The former may itself comprise several filters imposed by general intestinal digestive activities^34,35^, the constricted region that sorts incoming bacteria^36,37^, the M4 bulb that digests bacterial cells^38,39^ and antimicrobial effectors that regulate bacterial populations within the M4 organ^34,40^— specializations of the stinkbug alimentary tract for microbial symbiosis^41,42^ (Fig. 6). How these intestinal regions contribute to symbiont population filtering, and what molecular mechanisms mediate bacterial sorting, killing and selection within them, remain open questions. Transcriptomic and functional studies of these structures micro-dissected from newborn stinkbug nymphs should help resolve these questions.

### A demographic link across parasitism–mutualism continuum

Serial bottlenecks are also pervasive in pathogenic and parasitic infections, where microbial lineages repeatedly experience transmission, host entry and within-host dissemination^43,44^. Their cumulative effects can determine infection outcomes and trajectories of host–microbe coevolution^45,46^. Extending this principle to mutualists provides a common demographic framework for associations conventionally treated as distinct. Changes in the location and strength of successive filters may therefore accompany—and potentially facilitate— evolutionary transitions along the parasitism–mutualism continuum.

## Conclusion and outlook

Chromosomal barcoding reveals that the demographic history of vertically transmitted symbionts cannot be inferred from cell abundance alone. Mutualistic evolution expanded the set of bacterial lineages able to establish within the host, whereas development of the transmission organ imposed a later, spatially localized loss of diversity. These findings identify effective population size as an evolvable property of host–symbiont interactions and establish serial bottlenecks as a general framework for understanding symbiont inheritance. Applying lineage-resolved measurements across hosts, tissues and generations should reveal how individual demographic filters shape genetic drift, selection, genome evolution and the long-term stability of symbiosis.

## Acknowledgments

We thank Reiko Okura for technical assistance. This study was supported by the Japan Science and Technology Agency ERATO grant number JPMJER1902 (T.F., R.K., C.F. and Y.W.) and CREST grant number JPMJCR25B4 (T.F.), and the Japan Society for the Promotion of Science (JSPS) KAKENHI grant numbers JP24H02298 and JP24H02289 (T.F. and M.M.) and JP26H01831 (C.F.).

## Author contributions

C.F. and T.F. conceived the project and designed the experiments. T.M., R.K., M.M. and A.S. conducted most of the experimental works including barcoded bacterial library construction, inoculation of barcoded bacteria to aseptic newborn nymphs, insect rearing and evaluation of effects on host phenotypes, dissection of symbiotic organs and barcode genotyping, quantitative monitoring and histological visualization of bacterial populations, and others.

H.K. supported barcode genotyping. Y.W. provided fluorescence-labeled bacterial strains. C.F. and T.F. wrote the paper with input from all authors. All authors approved the final version of the manuscript.

## METHODS

### Insect strain

An inbred laboratory strain of the brown-winged green stinkbug *P. stali*, established from adult insects collected at Tsukuba, Ibaraki, Japan, was used. The insects were reared on sterilized peanuts and sterilized 0.05% ascorbic acid-supplemented water at 25 ± 1 °C and 50 ± 5% relative humidity under a long-day regime of 16 h light and 8 h dark as described^22,47^.

### Bacterial strains

Bacterial strains used in this study are listed in Table S2. LB broth or LB agar plates (Nacalai Tesque, Inc., Kyoto, Japan) were used for bacterial culturing at 37 °C for *E. coli* and at 30 °C for *Pantoea* sp. SymD.

### Construction of chromosomal barcode integration system

The barcoding system follows the two-plasmid Tn7 design of the previous study^21^, in which the transposase genes *tnsABCD* and the Tn7 arms are placed on separate plasmids so that the cells can be preconditioned for transposition before the barcode cargo is introduced, and so that no barcode can persist outside the chromosomal *attTn7* site. We retained this architecture and the barcode cassette sequence of the original study, but rebuilt both plasmids so that their selection markers are compatible with our host strains, which already carry a kanamycin-resistance cassette (*intS::nptII*), and with *Pantoea* sp. SymD, which cannot be cured at 37 °C. All plasmids and primers are listed in Tables S2 and S3.

The helper plasmid was derived from pGRG25 (Addgene #16665)^48^. The Tn7 arms were deleted by inverse PCR with primers pGRG25-dLR-F/R, which introduce flanking XhoI sites, followed by XhoI digestion and self-ligation, giving pGRG25ΔLR. The ampicillin-resistance gene was then replaced by the spectinomycin-resistance gene *specR*, amplified from pRedCas9 (Addgene #71541)^49^ with primers specR-F/R, using NEBuilder HiFi DNA Assembly (New England Biolabs) on a backbone amplified with pGRG25-bb-F/R. The resulting plasmid, pGRG25ΔS, carries *tnsABCD* under an arabinose-inducible pBAD promoter on a temperature-sensitive pSC101 replicon. Replacing *ampR* with *specR* was necessary because ampicillin selection is used in the second step of our procedure.

The integration plasmid was built on pTn7·xylS (Addgene #122591)^50^, which carries an R6Kγ *pir*-dependent origin and therefore replicates only in a *pir*+ host (TransforMax EC100D *pir*+, LGC Biosearch Technologies). Two selection markers of pTn7·xylS were exchanged independently: the gentamicin-resistance gene was replaced by *ampR* from pUC19^51^ (primers pTn7-bbA-F/R and ampR-F/R), and *neoR* was replaced by *cat* from pACYC184^52^ (primers pTn7-bbC-F/R and cat-F/R), yielding pTn7A·xylS and pTn7C·xylS, respectively. The *xylS* region of pTn7C·xylS was then replaced by a 288-nt barcode cassette, identical in sequence to that used in the previous study^21^, and synthesized as a double-stranded gBlock (Integrated DNA Technologies), giving pTn7C·BCM. The cassette carries a 15-nt variable region flanked by sequences complementary to the Illumina Nextera adaptor primers, so that barcodes can be amplified and indexed in two PCR steps.

Finally, the fixed barcode of pTn7C·BCM was randomized and *ampR* was restored alongside *cat* in a single assembly: the plasmid was amplified with BCR-rand-F/R, in which the barcode position is specified as fifteen consecutive N residues, and the R6Kγ origin together with *ampR* was amplified from pTn7A*·xylS* with R6K-ampR-F/R; the two products were joined with NEBuilder HiFi DNA Assembly. The assembly was electroporated into EC100D *pir*+ cells (1.8 kV, 1-mm cuvette; MicroPulser, Bio-Rad) and plated on LB agar containing 100 µg/mL carbenicillin and 20 µg/mL chloramphenicol, so that only products carrying both the *cat* marker of pTn7C·BCM and the *ampR* marker supplied by the R6Kγ fragment were recovered. Each electroporation yielded 1,000 to 5,000 transformants, and 70 independent electroporations were therefore pooled to give of the order of 10^5^ independent barcodes. Colonies were scraped from the plates, pooled, and the plasmid DNA was extracted with a QIAprep Spin Miniprep Kit (Qiagen). This pool is referred to as the barcode plasmid library, pTn7CA·BCR.

### Chromosomal integration of barcode library into *E. coli* and SymD cells

Barcodes were integrated into the *attTn7* site of four recipient strains, namely the pre-evolution *E. coli* strain Anc, the post-evolution *E. coli* strain CmL, the post-evolution *E. coli* strain GmL and the native *P. stali* symbiont *Pantoea* sp. D (SymD), in two steps. Each strain was first transformed with the helper plasmid pGRG25ΔS and maintained in LB containing 50 µg/mL spectinomycin. An overnight culture was diluted 1:100 into 1.5 mL of the same medium, grown for 1.5 h with shaking, and induced with 0.2% (w/v) L-arabinose for 30 min to express the Tn7 transposase before the barcode cargo was introduced. Preconditioning the cells in this way, rather than supplying the transposase and the cargo together, is the feature of the two-plasmid design that we retained from the previous study^21^.

The induced culture was chilled on ice and prepared as 50 µL of electrocompetent cells, to which 10 ng of the barcode plasmid library pTn7CA·BCR was added. After electroporation, the cells were allowed to recover in 1 mL of SOC at 30 °C for 1 h and plated on LB agar containing 100 µg/mL carbenicillin, which selects for the integrated cassette. *E. coli* transformants were incubated overnight at 37°C, a non-permissive temperature for the pSC101 replicon of pGRG25ΔS, so that the helper plasmid was lost during outgrowth. SymD does not grow at 37 °C and was therefore incubated at 30 °C, at which the helper plasmid is retained. Because the integration plasmid carries an R6Kγ origin and cannot replicate in a *pir*^−^ host, no barcode can persist episomally even when the helper plasmid is not cured; this is the property of the design that makes it applicable to bacterial strains, such as SymD, that cannot be grown at the non-permissive temperature^21^.

Electroporations were repeated until approximately 100,000 colonies for the *E. coli* strains and 40,000 colonies for SymD were obtained. All colonies were scraped from the plates, pooled and mixed thoroughly, and the suspension was adjusted to OD₆₀₀ = 2.5 in 20 mL, corresponding to 1 × 10^10^ cells. An equal volume of 30% (v/v) glycerol was added, and the 40 mL suspension was dispensed into fifty 800 µL aliquots, each containing 2 × 10⁸ cells, and stored at −80 °C as the chromosomally barcoded libraries. Genomic DNA was extracted from one aliquot using a DNeasy Blood & Tissue Kit (Qiagen) and used to characterize each library by amplicon sequencing (see below).

### Characterization of chromosomal barcode libraries

The diversity of each chromosomal library was determined by amplicon sequencing of genomic DNA extracted from the pooled transformants. The four libraries, Anc, CmL, GmL and SymD, contained 6.5 × 10^4^, 6.5 × 10^4^, 5.6 × 10^4^ and 3.5 × 10^4^ unique barcodes, respectively (Table S1). The barcode frequencies within each library were not uniform, as expected when colonies of differing size are pooled, but no small subset of barcodes dominated: the most abundant barcode never exceeded 6 × 10⁻⁴ of the reads, and the inverse Simpson index corresponded to 54–59% of the number of unique barcodes (Table S1). The expected number of distinct barcodes carried by a sample of *N* cells drawn from a library was computed from the empirical frequency distribution as *E*[*K*] = ∑*_b_*[1 − (1 − *f_b_*)*^N^*], where *K* is the number of distinct barcodes in the sample and *f_b_* is the relative frequency of barcode *b* in the library, with the standard deviation taken from the corresponding Poisson binomial variance. An inoculum of 10^4^ cells, which is the order of magnitude ingested by a newborn nymph, was expected to carry roughly 8,000 barcodes in each library (Table S1).

### Bacterial inoculation and rearing of nymphs

Egg masses of *P. stali* collected within 24 h after oviposition were immersed in 4% formaldehyde solution for 20 min, rinsed twice with sterile water for 10 min each, and air-dried in a biosafety cabinet to eliminate surface-associated bacteria. Approximately 84 surface-sterilized eggs (consisting of six egg masses) were placed in each 6 cm plastic Petri dish containing a sterile cotton pad and kept at 25 °C in a humidified container. Seven days after oviposition, 1.5 mL suspension of barcoded bacteria adjusted to 2.0 x 10^7^ cells/mL was applied to the cotton pad, and newly hatched nymphs were allowed to acquire the bacteria from the soaked cotton pad for 3 h. A subset of the nymphs that had ingested the bacterial suspension was sampled and stored at –80 °C. The remaining nymphs were transferred to sterile 9 cm Petri dishes. Four to five days later, after molting to the second instar, the nymphs were provided with sterilized peanuts and ascorbic acid-supplemented water. Several days later, the nymphs were transferred to rearing containers containing sterilized filter paper strips, peanuts and ascorbic acid-supplemented water. The rearing setup was renewed weekly while nymphal development was monitored.

### Dissection and sampling of adult tissues and eggs

After adult emergence, males and females were individually paired, and each pair was kept in a 9 cm Petri dish. Once each female started oviposition, the first egg mass of unstable quality was discarded and the second and later egg masses were collected and stored at –80°C until DNA extraction. After egg collection was completed, the adult females were dissected with forceps under a stereomicroscope in sterilized phosphate-buffered saline (PBS; 137 mM NaCl, 2.7 mM KCl, 10 mM Na₂HPO₄, and 1.8 mM KH₂PO₄, pH 7.4), by which the symbiotic organ (M4) was isolated. The posteriormost symbiotic region (SE) was separated from the isolated M4 using micro-scissors, and the remaining portion was divided into four equal sections, designated S1–S4, from anterior to posterior. These tissue samples were subjected to DNA extraction immediately after dissection.

### DNA preparation and bacterial quantification from insect tissues

DNA was extracted from frozen nymphs, frozen egg masses, and freshly dissected M4 sections using the QIAamp DNA Mini Kit (Qiagen, Germany) and eluted in 50 µL. Bacterial titers in terms of genome copy number in the DNA samples were measured by quantitative PCR. For *E. coli*-infected samples, quantitative PCR targeted the *nptII* gene, which is integrated as a single copy in the *E. coli* genome, using primers Tn5-1789F and Tn5-1879R. For SymD-infected samples, quantitative PCR targeted the single-copy *groEL* gene using primers DgroL243F and DgroL342R (Table S3). Quantitative PCR was performed using the KAPA SYBR FAST qPCR Kit Universal (Roche, Basel, Switzerland) on a LightCycler 96 System (Roche). Each 20 µL reaction mixture contained 10 µL of 2× KAPA SYBR FAST qPCR Master Mix, 1.2 µL each of 5 µM forward and reverse primers, 5 µL of template DNA, and 2.6 µL of nuclease-free water. The thermal cycling conditions consisted of an initial denaturation at 95 °C for 180 sec, followed by 40 cycles of 95 °C for 5 sec and 60 °C for 10 sec. A melting curve analysis was subsequently performed from 60 °C to 95 °C. Standard curves were generated using serially diluted genomic DNA of *E. coli* or SymD.

### Evaluation of bacterial infection dynamics during early nymphal stages

Bacterial inoculation was performed as described above. At 30 min after the initiation of inoculation, all nymphs apart from the cotton pad soaked with bacterial suspension were removed. The remaining inoculated nymphs were sampled at 0 (before inoculation), 1, 2, 3, 6, 24, 48, 72, 120 and 168 h after inoculation and immediately placed on ice to immobilize them. The body weight of each nymph was measured using an MT5 microbalance (METTLER TOLEDO, Greifensee, Switzerland). Each sampled nymph was homogenized in 150 µL of ice-cold PBS. Of the resulting homogenate, 50 µL was spread onto LB agar plates and incubated overnight at 30 °C. Colony formation units (CFUs) on the LB agar plates were counted using a semi-automated image-analysis script developed in Python 3.12.15. Image processing was performed using OpenCV 4.11.0, NumPy 1.26.4, and SciPy 1.13.1, whereas pandas 2.2.2 was used to organize detected coordinates and analysis results and to export the data in CSV format. DNA was extracted from the remaining 100 µL of each homogenate using the QuickGene-AutoS DNA Tissue Kit (AS-DT; KURABO, Japan) and QuickGene-Auto12S (KURABO), with minor modifications to the manufacturer’s protocol. Briefly, 100 µL of the homogenate was mixed with 80 µL of Tissue Lysis Buffer MDT and 20 µL of Proteinase K EDT and incubated at 55 °C for 45 min. Subsequent steps were performed according to the manufacturer’s standard protocol using the QuickGene-Auto12S, and DNA was eluted in a final volume of 50 µL. The DNA samples were subjected to quantitative PCR to quantify bacterial titers in terms of genome copy number (*nptII* gene copies for *E. coli* and *groEL* gene copies for SymD) as described above.

### Visualization of bacterial localization within host tissues

Bacteria smeared on the egg surface were visualized by SYTOX Green staining. Egg masses laid by *E. coli*-infected females were fixed in PBS containing 4% formaldehyde for 30 min at room temperature. After several rinses with PBS, the egg masses were stained for 10 min in PBS containing 5 µM SYTOX Green (Thermo Fisher Scientific, Eugene, OR, USA). After several washes with PBS, the stained egg masses were mounted in SlowFade Diamond antifade mountant (Thermo Fisher Scientific) using a 0.5-mm-thick silicone rubber sheet as a spacer. Low-magnification images of the mounted egg masses were acquired using a fluorescence stereomicroscope SMZ25 (Nikon, Tokyo, Japan). High-magnification images were acquired using a confocal laser scanning microscope AX (Nikon). For the eggshell, autofluorescence signals in the red to far-red range (644–750 nm) were imaged under excitation with a 561 nm laser.

To visualize bacteria colonizing the midgut symbiotic organ, we constructed *E. coli* strains that constitutively express the mCherry fluorescent protein from the chromosomal *intS* locus. First, the PLtetO-1 promoter, a ribosome-binding site, the *mCherry* gene, the T1T2 terminator, and the chloramphenicol resistance gene (*cat*) were assembled at the multiple cloning site of the pMW118 plasmid. This genetic module was amplified by PCR with flanking sequences and integrated into the *intS* locus of *E. coli* BW25113/pKD46 following the standard Wanner method^53^. The temperature-sensitive, lambda Red recombinase-expressing plasmid pKD46 was eliminated by culturing the transformed cells at 37°C. The integrated module was subsequently transferred into Anc, CmL, and GmL by P1 transduction. mCherry-expressing strains were selected by culturing in the presence of chloramphenicol, and correct integration was confirmed by Sanger sequencing of the target locus. In SymD, *mCherry* gene was integrated by triparental mating using pUX-BF13 and a modified pURR25, in which the *GFP* gene was replaced with *mCherry*, as reported previously^54^. Each bacterial strain was inoculated to aseptic newborn nymphs of *P. stali*, which were reared until the fifth-instar or adult stage. The alimentary tracts were then dissected, fixed with 4% paraformaldehyde in PBS, and washed with PBS containing 0.1% Triton X-100. Nuclei and muscle fibers were counterstained with 4′,6-diamidino-2-phenylindole and Alexa Fluor 488-conjugated phalloidin, respectively. The samples were mounted in 80% glycerol and observed using the fluorescence microscopes as described above.

### Deep sequencing of barcode amplicons

The same amplicon protocol was used for the pTn7CA·BCR plasmid library, for the four chromosomal libraries, and for every sample prepared from the insects. The barcode-carrying cassette was amplified directly from purified plasmid DNA or genomic DNA with primers BC-seq-F/R (Table S3), which are identical to the Illumina Nextera adaptor sequences and anneal to the constant regions flanking the 15-nt barcode. Dual indices were then added with the Nextera XT Index Kit v2, and the sequencing libraries were prepared according to the manufacturer’s protocol (Illumina, San Diego, CA, USA). Sequencing was performed on an Illumina MiSeq System with the MiSeq Reagent Kit v3 (150 cycles), giving paired-end reads of 76 bp. Because the barcode and its flanking constant regions lie entirely within Read 1, only Read 1 was used for barcode extraction, and both reads were deposited in the Sequence Read Archive (Table S4). Barcodes were identified in 63.5 to 99.1% of the reads in each sample (median 95.8%). After barcode extraction and clustering, the 250 samples used in the analyses yielded 50,621,482 reads in total, with 65,230 to 785,025 reads per sample (median 183,406). The four chromosomal libraries were sequenced more deeply, to between 4.2 and 12.2 million reads each (Table S1).

Carry-over between experimental samples was quantified using the barcodes that dominate a single insect. Of the 104 barcodes that exceeded a relative frequency of 10% in a symbiotic organ, none did so in more than one insect, indicating that no large-scale contamination or sample mix-up had occurred. The same barcodes were nevertheless detected at low frequency in other insects. Such detections may arise by chance, because a barcode present in the inoculum can be ingested by more than one insect, or from carry-over during sample handling or sequencing; their frequencies therefore place an upper bound on the level of carry-over. Across all 4,501 combinations of a sample and a barcode dominant in another insect of the same strain, 661 gave a detectable signal, with a median relative frequency of 1.9 × 10⁻⁵, and only 17 (0.4%) exceeded 0.1%. The detection threshold of 0.1% used throughout this study therefore excludes almost all of these detections, whatever their origin.

### Analysis of sequencing data

Low-quality reads were removed with fastp v0.21.0 (-q 30)^55^. The 15-nt barcode was located in Read 1 by matching the constant sequences that flank it (pattern GCCGG[15]TATCT), and the extracted barcodes were clustered with Bartender v1.1 (-d 3, -z -1)^56^ to merge sequences differing by sequencing or PCR errors. Each cluster was represented by its most abundant member and the read counts were summed within clusters. Because cluster identifiers are assigned independently in each sample, clusters were matched between samples by this representative sequence. Within each sample a barcode was scored as detected when its relative frequency exceeded 0.1%, except for the newborn nymphs in which the symbiont population is too diverse for any barcode to reach that frequency and all detected barcodes were counted. Repeating the analyses with a threshold of 0.01% did not alter the conclusions.

The identity of every sample was verified from its barcode composition. Each barcode was assigned to the insect in which it reached its highest relative frequency across the five regions of the adult symbiotic organ. This assignment is unambiguous because the dominant clones are specific to a single insect. The assignments used in the analyses are listed in Table S4.

### Statistics and reproducibility

Statistical analyses were performed in Python 3.12.3 with NumPy 2.4.4, SciPy 1.17.1, pandas 3.0.2 and statsmodels 0.15.0. Figures were drawn with Matplotlib 3.10.8, and figures were assembled and edited using Affinity Designer 2.6.5.

No statistical method was used to predetermine sample size, the experiments were not randomized, and the investigators were not blinded during data collection or analysis.

Claude (Anthropic) was used to assist with the analysis of the barcode sequencing data and with the preparation of the figures and the Methods. Microsoft Copilot was used to assist with the development of the image-analysis workflow and Python scripts for semi-automated colony counting. The colony-counting parameters and regions of interest were selected by the authors based on visual inspection of the detection overlays. All analytical decisions were made by the authors, who verified all results reported here.

## Data availability

The sequencing reads generated in this study have been deposited in the NCBI Sequence Read Archive under BioProject accession PRJNA1551028. Source data for all figure panels are provided with this paper. All other data supporting the findings of this study are available within the paper and its Supplementary Information.

## Code availability

The scripts used for sample assignment, barcode counting, diversity and similarity analysis, and the statistics reported in Figs. 2 and 4 and Figs. S2 and S6 are available at https://github.com/cfurusawa/symbiont-barcode-analysis and archived at Zenodo (https://doi.org/10.5281/zenodo.24273507). The other analyses used the publicly available software listed in Methods, with the versions and settings given there; no other custom code was used.

---

**Fig. S1.**
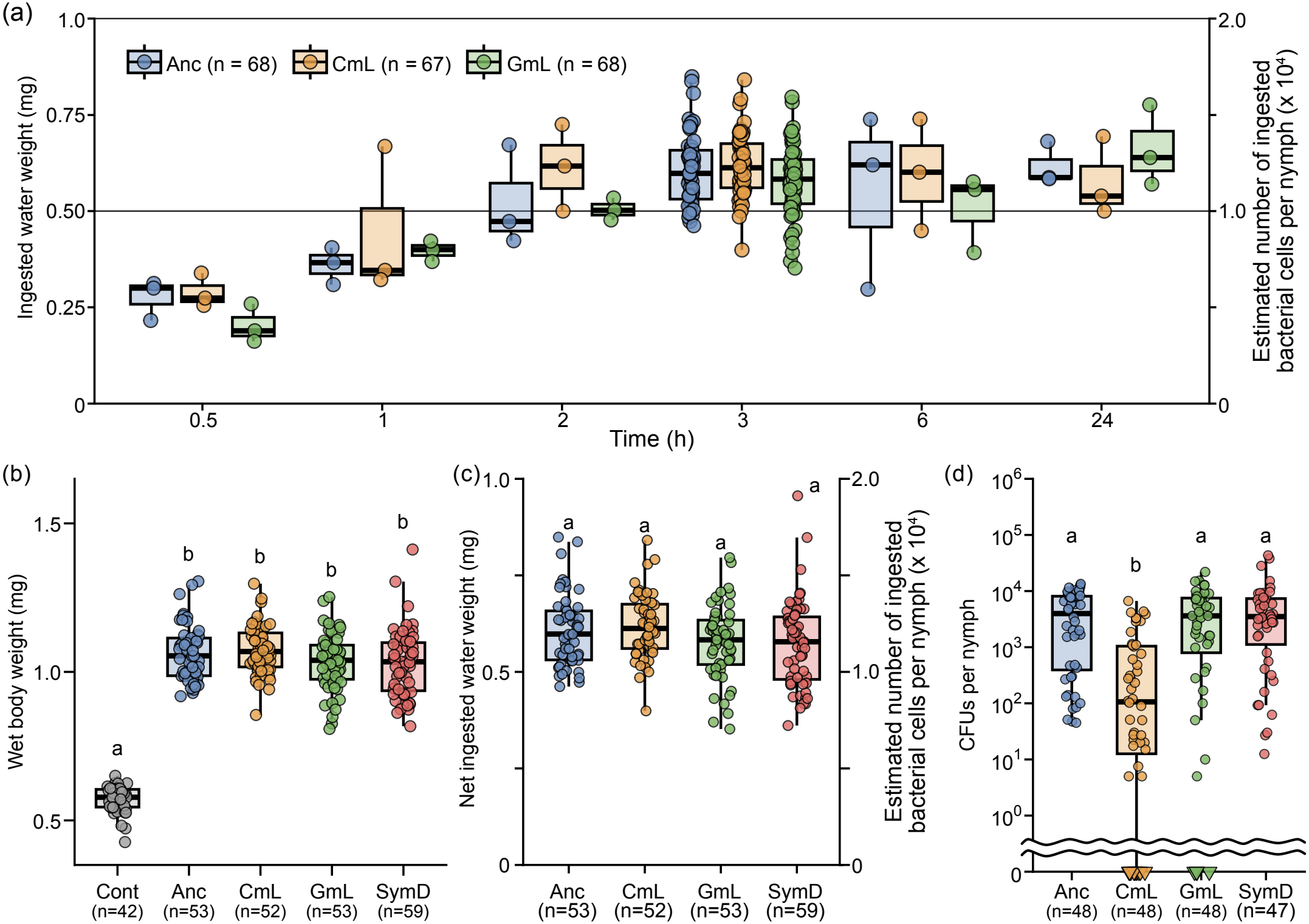
Quantification of nonsymbiotic and symbiotic *E. coli* strains Anc, CmL and GmL, and native *Pantoea* symbiont SymD upon initial establishment in newborn nymphs of *P. stali*. (a) Relationship between time (h) and quantity of ingested water (mg per nymph) when bacteria-suspended water (2 x 10^7^ cells per mL) is presented to newborn nymphs. Vertical axes indicate quantity of ingested water (left) and estimated number of ingested bacterial cells (x 10^4^ cells, right). Note that the nymphs fully ingest the bacteria-suspended water within 3 h. (b) Wet body weight (mg) of the nymphs after 3 h of water ingestion. Cont shows nymphs kept without water for 3 h. (c) Net ingested water quantity (mg) calculated by wet body weight of each nymph minus mean wet weight of Cont nymphs. Vertical axes indicate quantity of ingested water (left) and estimated number of ingested bacterial cells (x 10^4^ cells, right). (d) Number of cultivable bacterial cells in terms of colony formation units per nymph after 3 h of water ingestion. In (b–d), different alphabetical letters (a, b) show statistically significant differences (Dunn’s tests with Holm correction for multiple comparisons; *P* < 0.01).

**Fig. S2.**
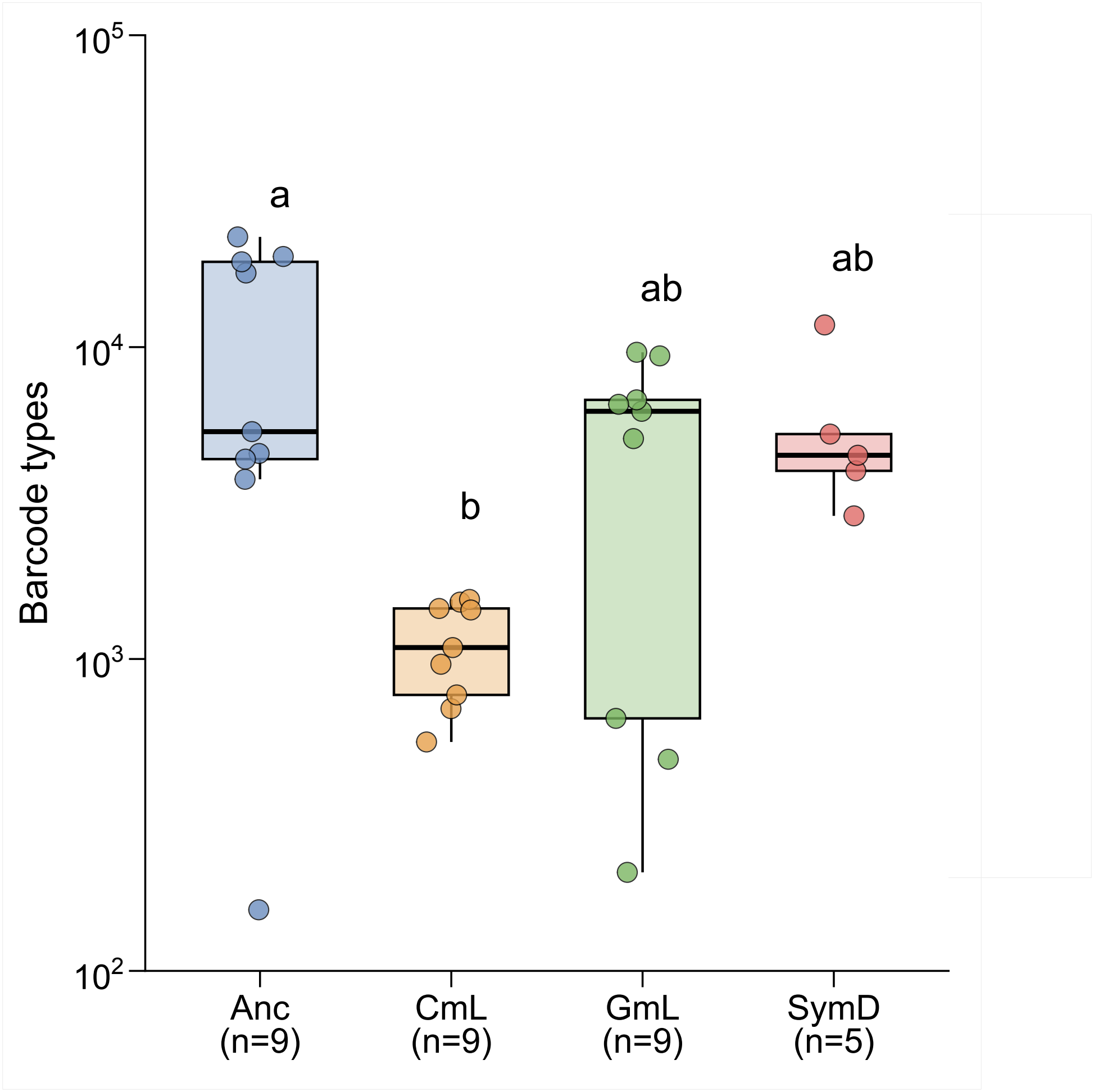
Number of detected DNA barcode types in newborn nymphs of *P. stali* just after inoculation of barcoded nonsymbiotic and symbiotic *E. coli* strains Anc, CmL and GmL, and native *Pantoea* symbiont SymD. Nymphs after inoculation of barcoded bacteria for 3 h were subjected to barcode sequencing. Different alphabetical letters (a, b) show statistically significant differences (Dunn’s tests with Holm correction for multiple comparisons; *P* < 0.01).

**Fig. S3.**
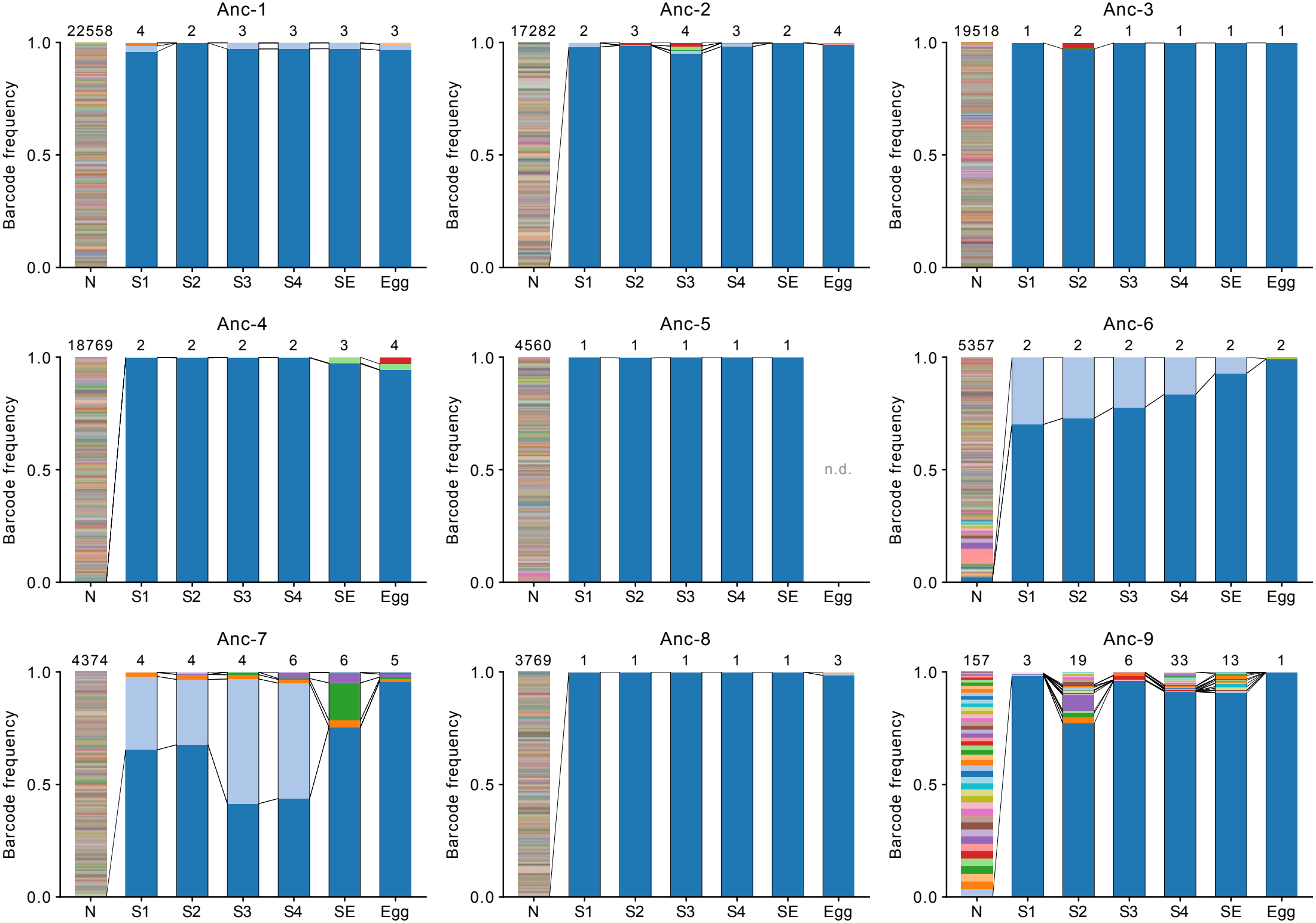
DNA barcode types and frequencies detected from newborn nymphs, midgut symbiotic regions of adult females, and egg masses laid by the adult females of *P. stali* inoculated with pre-evolution nonsymbiotic *E. coli* strain Anc. Anc-1 to Anc-9 represent nine independent inoculation groups. For each group, 75–84 newborn nymphs were provided with bacteria-suspended water for 3 h, and a nymph was subjected to DNA extraction and barcode genotyping (N), whereas remaining nymphs were reared to adulthood. An adult female was mated with a male and allowed to lay an egg mass, which was subjected to DNA extraction and barcode genotyping (Egg). Subsequently, the adult female was dissected to isolate the midgut symbiotic regions, which were subjected to DNA extraction and barcode genotyping (S1, S2, S3, S4 and SE). Each bar shows the barcodes exceeding a relative frequency of 0.01% in at least one sample of that individual, stacked in the order of their frequency in S1 and, for ties, in the following regions. All detected barcodes are shown for the newborn nymph. Lines connect the same barcode between adjacent samples and are drawn for barcodes exceeding 0.1% in at least one of the two. The number above each bar is the number of barcodes exceeding 0.1%, and the number of all detected barcodes for the newborn nymph. Note that the panel of Anc-1 is also shown in Fig. 2b.

**Fig. S4.**
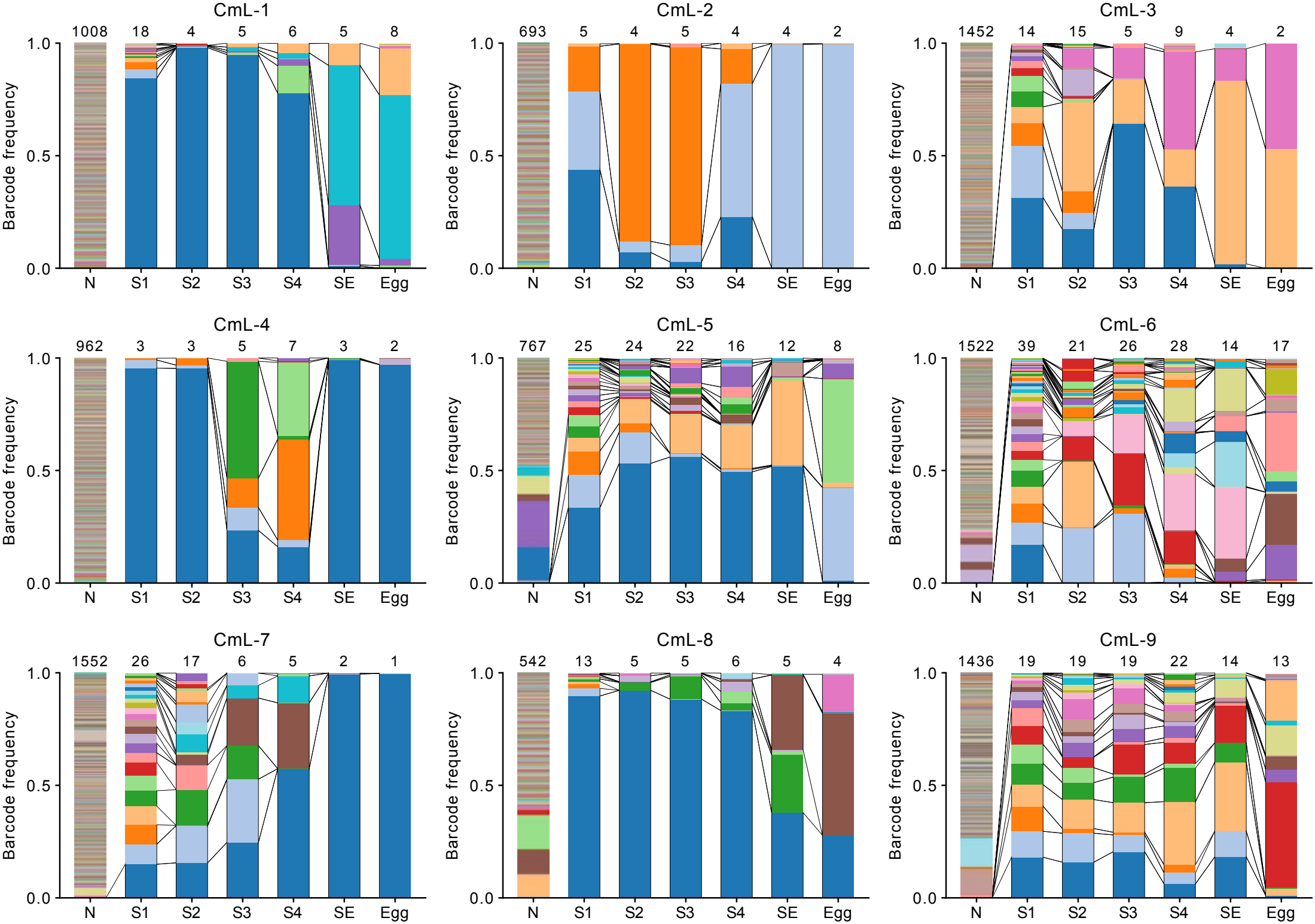
DNA barcode types and frequencies detected from newborn nymphs, midgut symbiotic regions of adult females, and egg masses laid by the adult females of *P. stali* inoculated with post-evolution symbiotic *E. coli* strain CmL. CmL-1 to CmL-9 represent nine independent inoculation groups. Sampling and display details are as shown in the caption of Fig. S3. Note that the panel of CmL-1 is also shown in Fig. 2e.

**Fig. S5.**
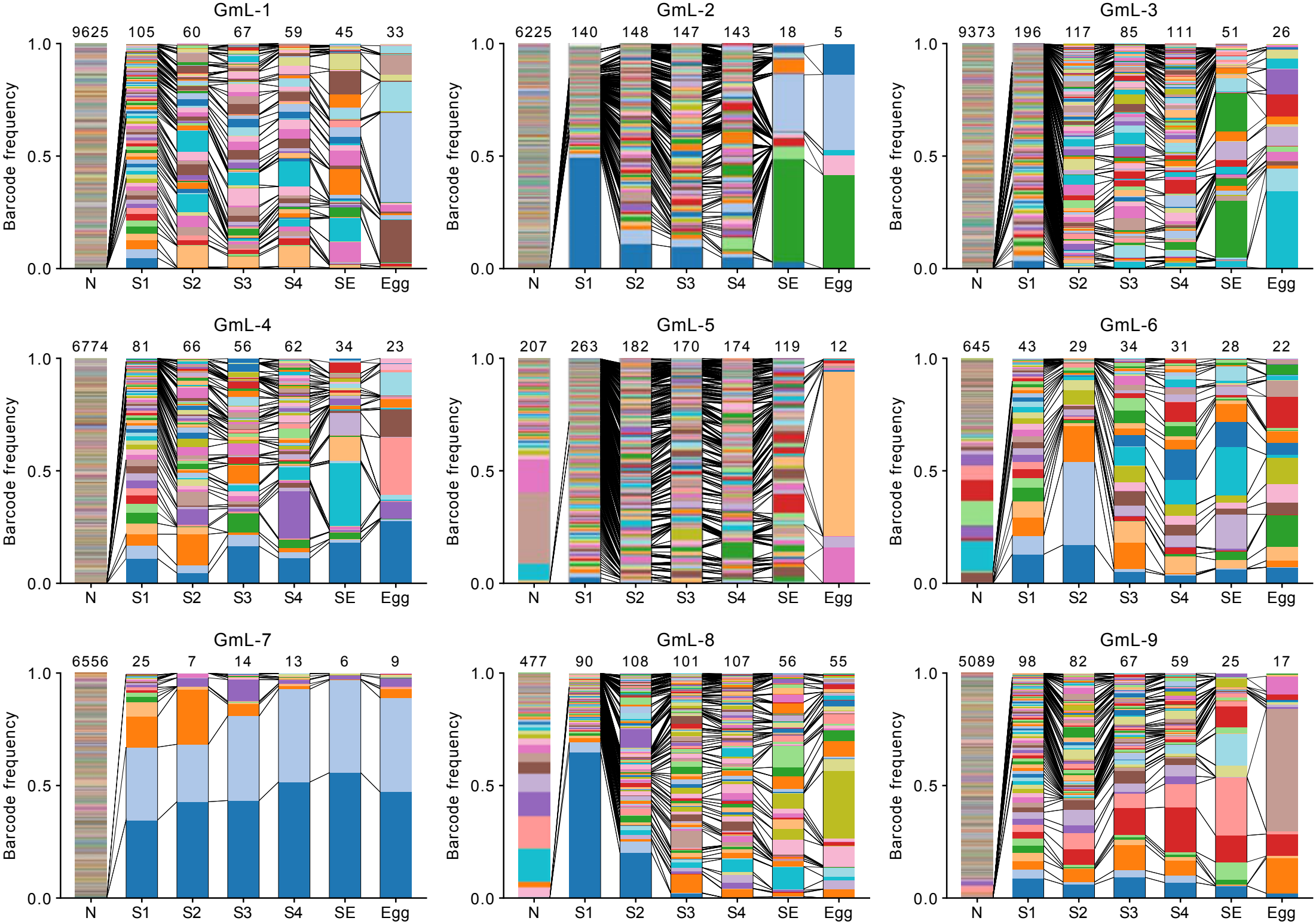
DNA barcode types and frequencies detected from newborn nymphs, midgut symbiotic regions of adult females, and egg masses laid by the adult females of *P. stali* inoculated with post-evolution symbiotic *E. coli* strain GmL. GmL-1 to GmL-9 represent nine independent inoculation groups. Sampling and display details are as shown in the caption of Fig. S3. Note that the panel of GmL-1 is also shown in Fig. 2h.

**Fig. S6.**
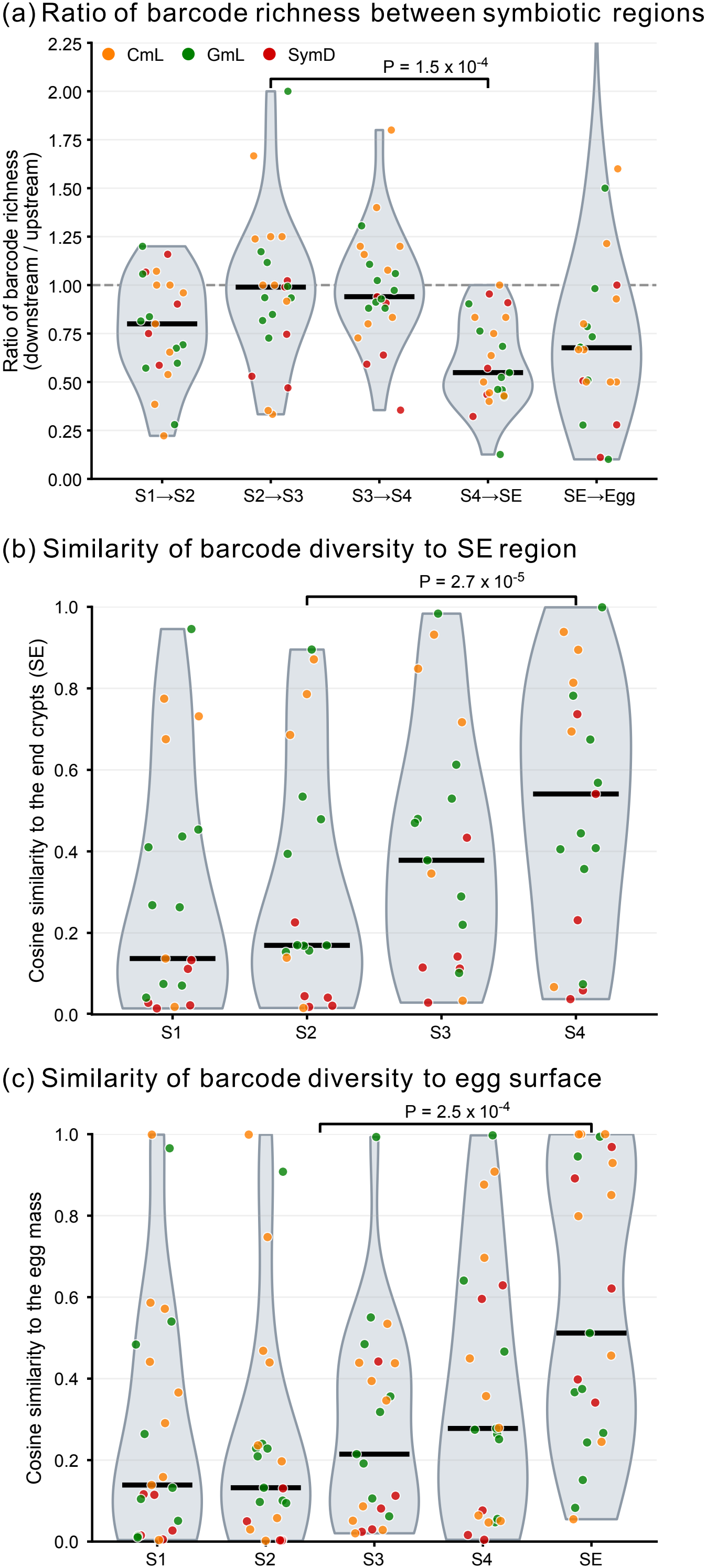
Changes in barcode diversity and composition across antero-posterior regions of the symbiotic organ and the egg mass. (**a**) Ratio of the number of barcodes between successive samples, calculated as the number in the downstream sample divided by that in the upstream sample. The dashed line indicates the level of no change. *P* value of Wilcoxon signed-rank test is for the comparison between the S4-to-SE transition and the mean of the three transitions within S1 to S4 of the same insect. (**b**) Cosine similarity of the barcode composition of the end crypts (SE) to that of each of the four anterior regions. *P* value of Wilcoxon signed-rank test is for the comparison between S4 and the mean of S1 to S3 of the same insect. (**c**) Cosine similarity of the barcode composition of the egg mass to that of each region of the symbiotic organ. *P* value of Wilcoxon signed-rank test is for the comparison between SE and the mean of S1 to S4 of the same insect. In all panels each point represents one individual, the horizontal bar indicates the median, and the shaded area shows the kernel density of the distribution. *n* = 23 individuals in (**a**) and (**c**), and *n* = 19 in (**b**). Here the data of CmL, GmL and SymD are analyzed whereas the data of Anc were excluded, on the ground that only one to four barcodes become established per individual for Anc, so that the similarity measures saturate at 0 or 1 and the ratio of barcode counts between adjacent regions is determined by the gain or loss of a single barcode.

**Fig. S7.**
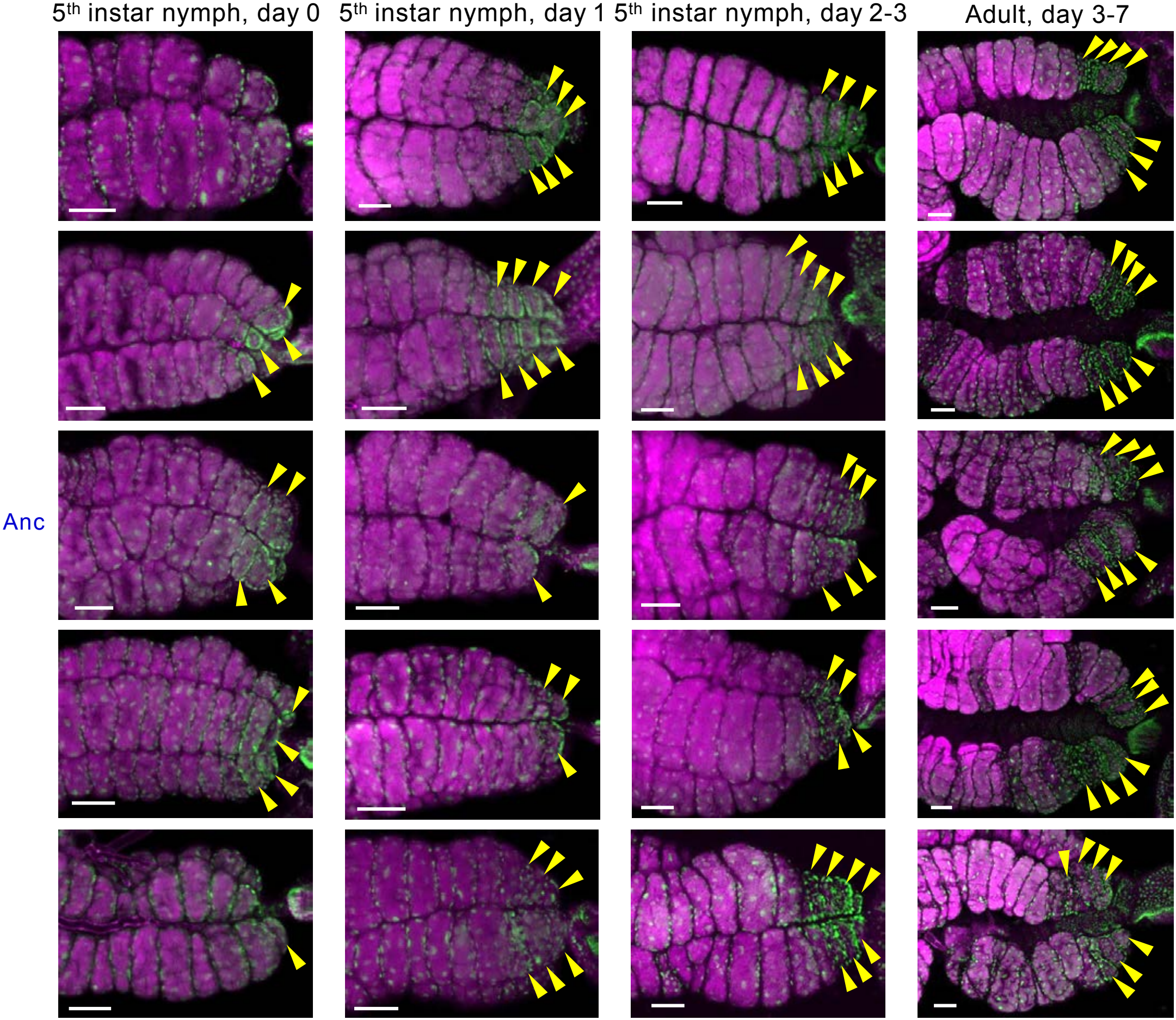
Formation process of posterior end crypts for vertical symbiont transmission in the symbiotic organ of *P. stali* infected with pre-evolution nonsymbiotic *E. coli* strain Anc. Five histological images for each column represent five different individuals. Arrowheads indicate newly formed end crypts. Scale bars show 100 μm. Nuclei are shown in green and bacteria in magenta.

**Fig. S8.**
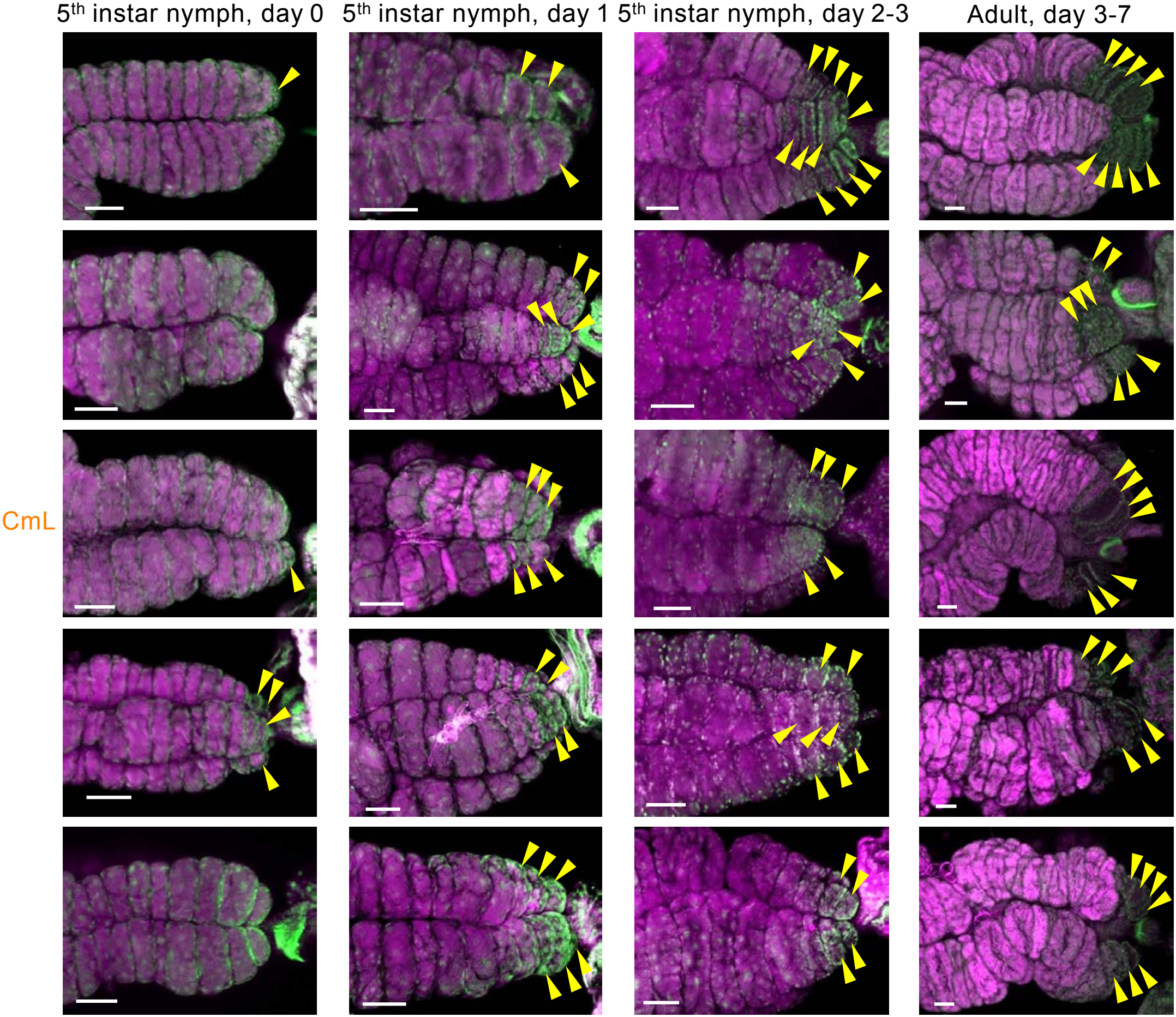
Formation process of posterior end crypts for vertical symbiont transmission in the symbiotic organ of *P. stali* infected with post-evolution symbiotic *E. coli* strain CmL. Five histological images for each column represent five different individuals. Arrowheads indicate newly formed end crypts. Scale bars show 100 μm. Nuclei are shown in green and bacteria in magenta.

**Fig. S9.**
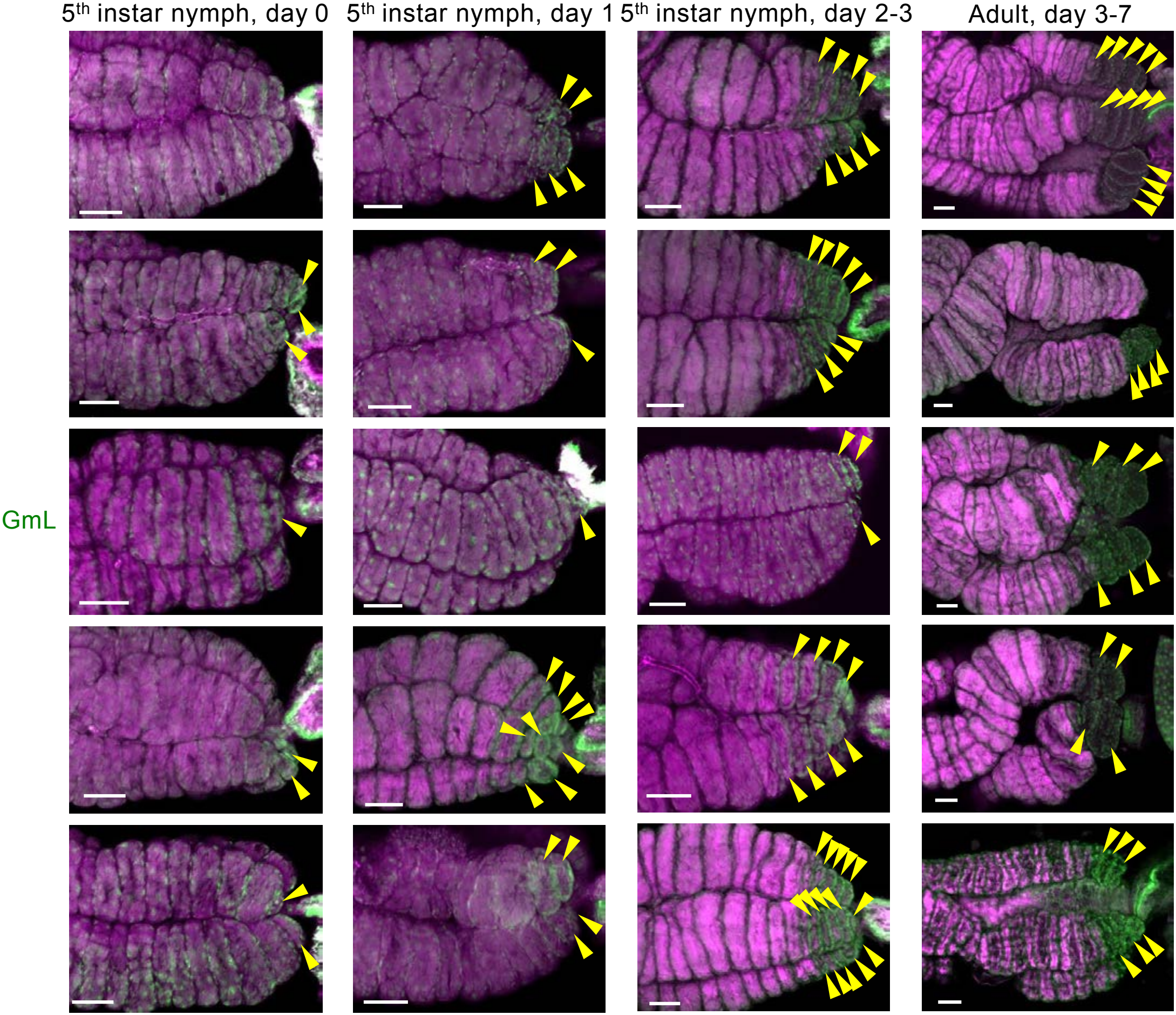
Formation process of posterior end crypts for vertical symbiont transmission in the symbiotic organ of *P. stali* infected with post-evolution symbiotic *E. coli* strain GmL. Five histological images for each column represent five different individuals. Arrowheads indicate newly formed end crypts. Scale bars show 100 μm. Nuclei are shown in green and bacteria in magenta.

**Fig. S10.**
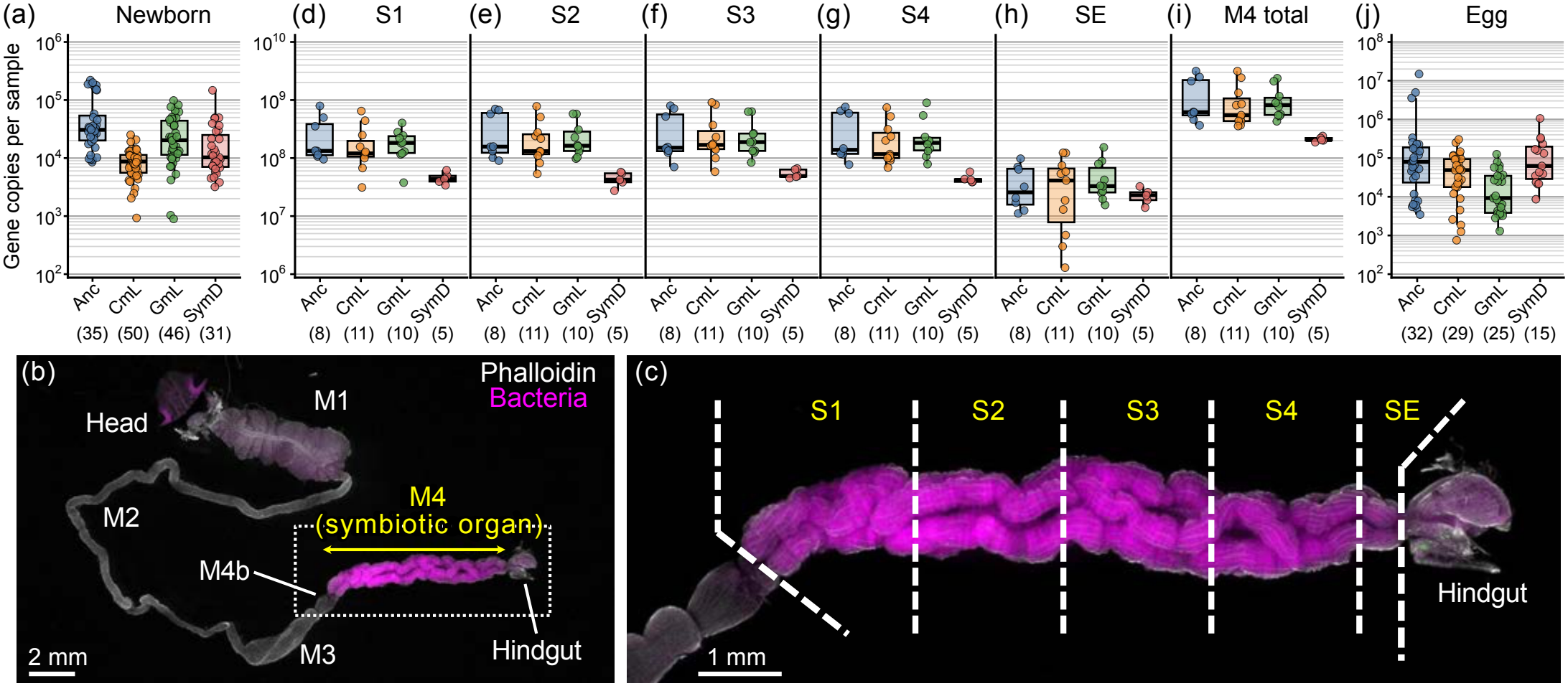
Population dynamics of native *Pantoea* symbiont strain SymD in *P. stali*. (**a**) Bacterial titers of SymD in comparison with those of the nonsymbiotic and symbiotic *E. coli* strains Anc, CmL and GmL in newborn nymphs 3 h after inoculation. (**b**) Dissected alimentary tract of an adult female infected with SymD. Morphologically defined midgut regions (M1, M2, M3, M4b and M4) are as described^30^, of which M4 is the symbiotic organ specialized for hosting bacteria. (**c**) Enlarged image of the M4 symbiotic organ. S1, S2, S3, S4 and SE show dissected sections of the symbiotic organ. (**d–i**) Bacterial titers of SymD in comparison with those of Anc, CmL and GmL in the dissected sections S1 (**d**), S2 (**e**), S3 (**f**), S4 (**g**), SE (**h**) and total (**i**), respectively. (**j**) Bacterial titers per egg mass of SymD in comparison with those of Anc, CmL and GmL. In (**a**) and (**d**)–(**j)**, bacterial titers are in terms of *groEL* gene copies per sample. Note that the data of Anc, CmL and GmL in (**a**) and (**d**)–(**j**) are common to the data in Fig. 1b, e-j and o.

**Fig. S11.**
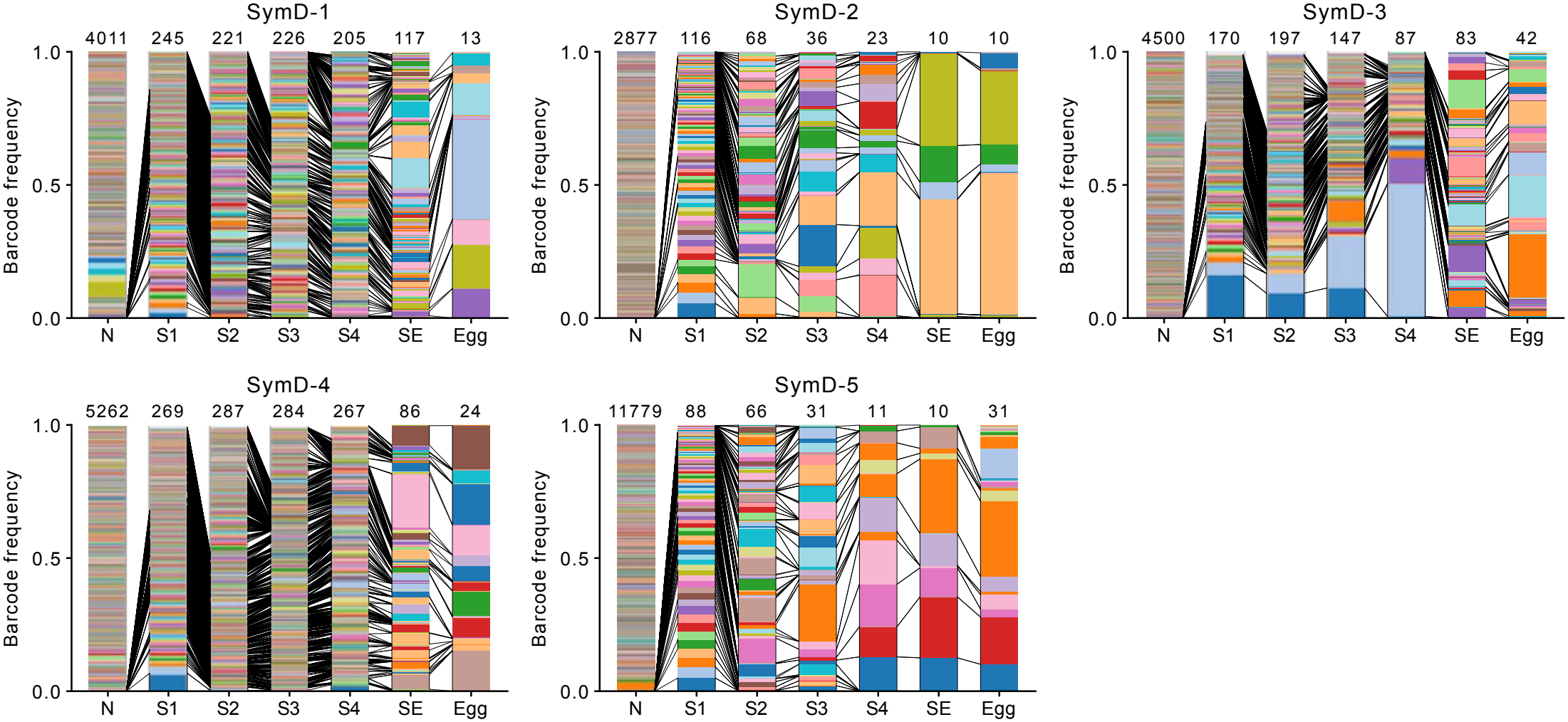
DNA barcode types and frequencies detected from newborn nymphs, midgut symbiotic regions of adult females, and egg masses laid by the adult females of *P. stali* inoculated with native *Pantoea* symbiont strain SymD. SymD-1 to SymD-5 represent five independent inoculation groups. Sampling and display details are as shown in the caption of Fig. S3. Note that the panel of SymD-1 is also shown in Fig. 4b.

**Fig. S12.**
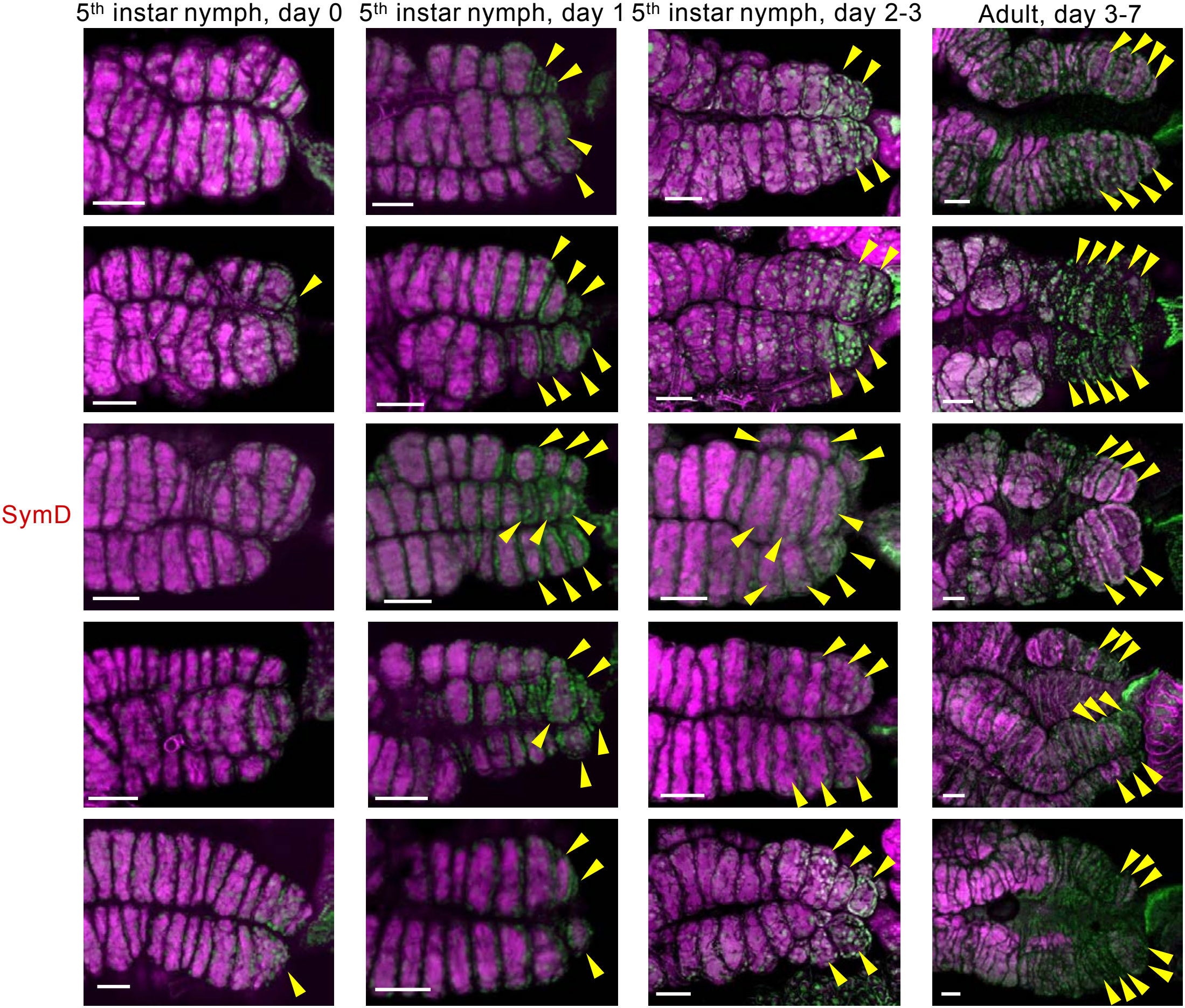
Formation process of posterior end crypts for vertical symbiont transmission in the symbiotic organ of *P. stali* infected with native *Pantoea* symbiont strain SymD. Five histological images for each column represent five different individuals. Arrowheads indicate newly formed end crypts. Scale bars show 100 μm. Nuclei are shown in green and bacteria in magenta.

**Fig. S13.**
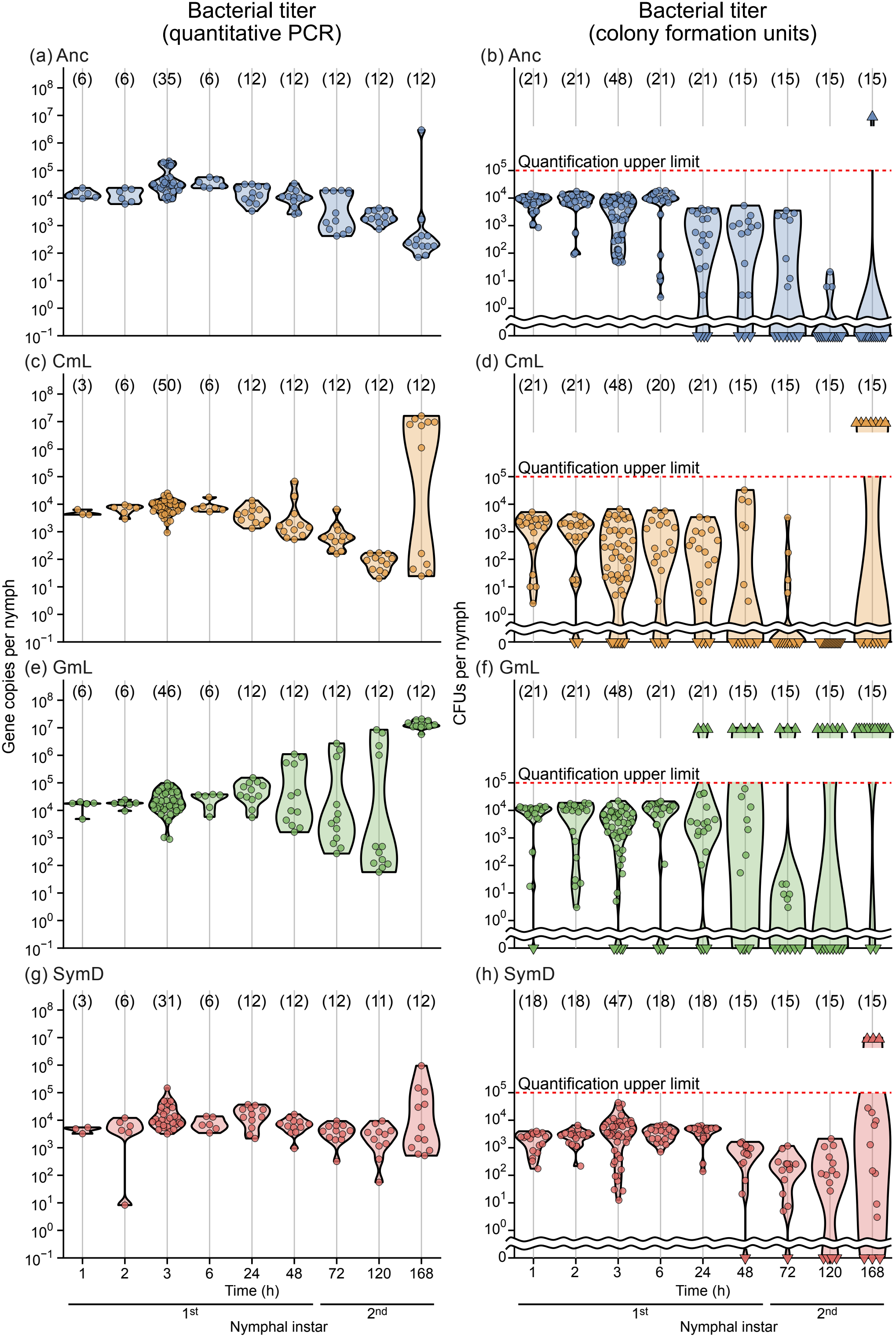
Population dynamics of nonsymbiotic *E. coli* strain Anc, symbiotic *E. coli* strains CmL and GmL, and native *Pantoea* symbiont SymD in early nymphal stages of *P. stali* from 1 h to 7 days after inoculation. (a–b) Anc. (c–d) CmL. (e–f) GmL. (g–h) SymD. (a, c, e) Bacterial titers in terms of *nptII* gene copies estimated by quantitative PCR. (g) Bacterial titers in terms of *groEL* gene copies estimated by quantitative PCR. (b, d, f, h) Bacterial titers in terms of colony formation units estimated by CFU assay.

**Table S1.** Barcode diversity of four chromosomal libraries.

| **Library** | **Bacterial strain [1]** | **No. of reads** | **No. of unique barcodes** | **Inverse Simpson index [2]** | **Inverse Simpson/unique barcodes** | **Maximum barcode frequency** | **E[K] for N = 10<sup>4</sup> [3]** | **SD of E[K]** |
|---|---|---|---|---|---|---|---|---|
| Anc | Pre-evolution ancestral nonsymbiotic *E. coli* strain BW25113 *intS*::*nptII ΔmutS* | 4,366,603 | 65,271 | 38,171 | 58.5% | 1.9E-04 | 8,836 | 83 |
| CmL | Post-evolution symbiotic *E. coli* strain CmL0521A | 4,449,804 | 64,955 | 38,460 | 59.2% | 1.7E-04 | 8,843 | 84 |
| GmL | Post-evolution symbiotic *E. coli* strain GmL0720A | 4,212,713 | 55,571 | 32,194 | 57.9% | 2.0E-04 | 8,647 | 81 |
| SymD | Native cultivable mutualistic symbiont of *P. stali, Pantoea* sp. D | 12,193,954 | 35,207 | 19,077 | 54.2% | 5.7E-04 | 7,909 | 72 |

[1] See Koga et al. (2022) Nat Microbiol 7, 1141 for Anc, CmL and GmL, and Hosokawa et al. (2016) Nat Microbiol 1, 15011 for SymD.
[2] The effective number of barcodes, calculated as 1/Σ *P<sub>i</sub>*<sup>2</sup>, where *P<sub>i</sub>* is the relative frequency of barcode *i*.
[3] The expected number of distinct barcodes carried by a sample of N cells drawn from a library, computed from the empirical frequency distribution as E[K] = Σ<sub>b</sub> [1 − (1 − f<sub>b</sub>)<sup>N</sup>], where f<sub>b</sub> is the relative frequency of barcode b in the library, with the standard deviation taken from the corresponding Poisson binomial variance.

**Table S2.**
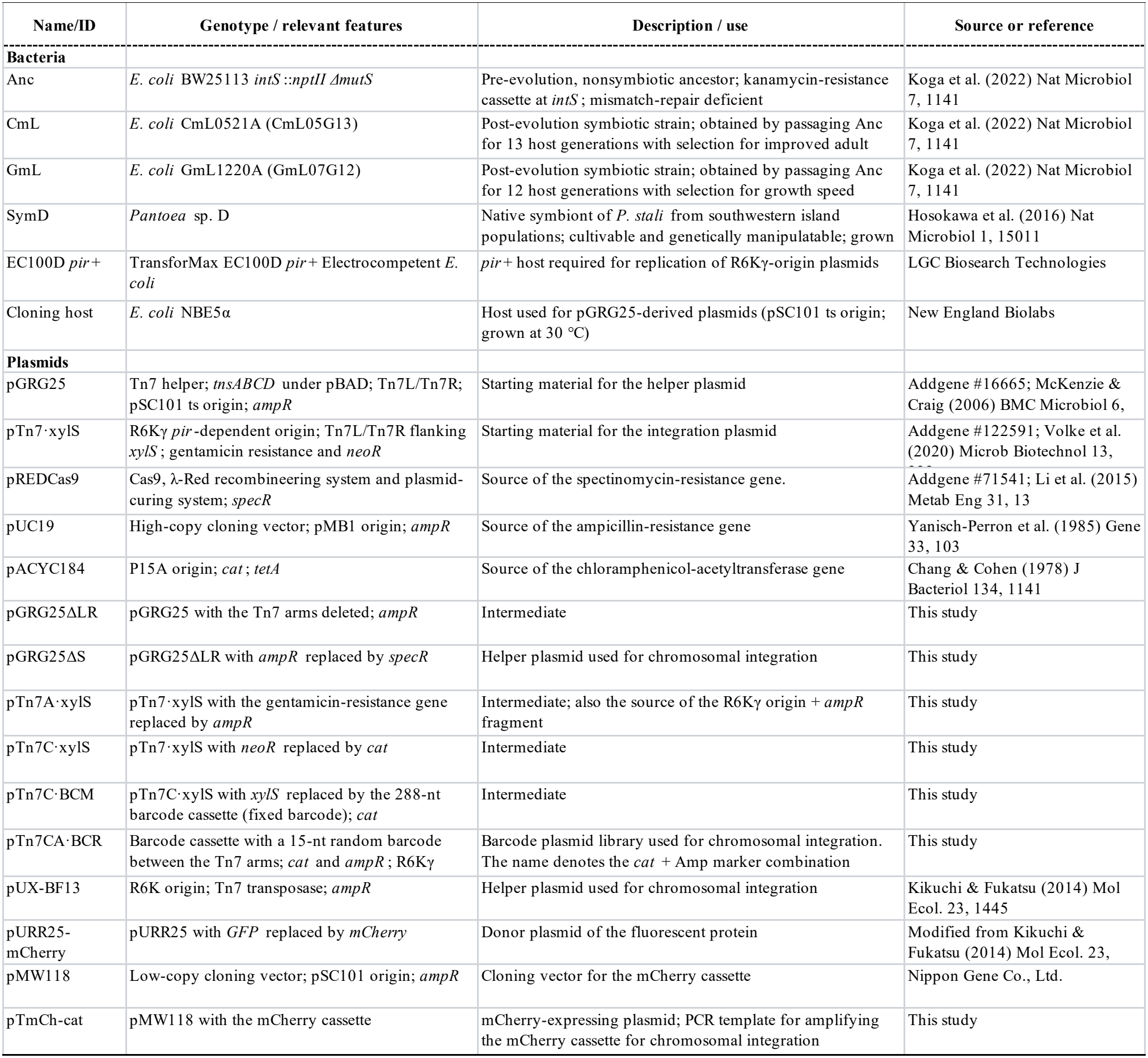
Bacteria and plasmids used in this study.

| **Name/ID** | **Genotype / relevant features** | **Description / use** | **Source or reference** |
|---|---|---|---|
| **Bacteria** |  |  |  |
| Anc | *E. coli* BW25113 *intS*::*nptII ΔmutS* | Pre-evolution, nonsymbiotic ancestor; kanamycin-resistance cassette at *intS*; mismatch-repair deficient | Koga et al. (2022) Nat Microbiol 7, 1141 |
| CmL | *E. coli* CmL0521A (CmL05G13) | Post-evolution symbiotic strain; obtained by passaging Anc for 13 host generations with selection for improved adult | Koga et al. (2022) Nat Microbiol 7, 1141 |
| GmL | *E. coli* GmL1220A (GmL07G12) | Post-evolution symbiotic strain; obtained by passaging Anc for 12 host generations with selection for growth speed | Koga et al. (2022) Nat Microbiol 7, 1141 |
| SymD | *Pantoea* sp. D | Native symbiont of *P. stali* from southwestern island populations; cultivable and genetically manipulatable; grown | Hosokawa et al. (2016) Nat Microbiol 1, 15011 |
| EC100D *pir*+ | TransforMax EC100D *pir*+ Electrocompetent *E. coli* | *pir*+ host required for replication of R6Kγ-origin plasmids | LGC Biosearch Technologies |
| Cloning host | *E. coli* NBE5α | Host used for pGRG25-derived plasmids (pSC101 ts origin; grown at 30 °C) | New England Biolabs |
| **Plasmids** |  |  |  |
| pGRG25 | Tn7 helper; *tnsABCD* under pBAD; Tn7L/Tn7R; pSC101 ts origin; *ampR* | Starting material for the helper plasmid | Addgene #16665; McKenzie & Craig (2006) BMC Microbiol 6, |
| pTn7·xylS | R6Kγ *pir*-dependent origin; Tn7L/Tn7R flanking *xylS*; gentamicin resistance and *neoR* | Starting material for the integration plasmid | Addgene #122591; Volke et al. (2020) Microb Biotechnol 13, [illegible] |
| pREDCas9 | Cas9, λ-Red recombineering system and plasmid-curing system; *specR* | Source of the spectinomycin-resistance gene. | Addgene #71541; Li et al. (2015) Metab Eng 31, 13 |
| pUC19 | High-copy cloning vector; pMB1 origin; *ampR* | Source of the ampicillin-resistance gene | Yanisch-Perron et al. (1985) Gene 33, 103 |
| pACYC184 | P15A origin; *cat*; *tetA* | Source of the chloramphenicol-acetyltransferase gene | Chang & Cohen (1978) J Bacteriol 134, 1141 |
| pGRG25ΔLR | pGRG25 with the Tn7 arms deleted; *ampR* | Intermediate | This study |
| pGRG25ΔS | pGRG25ΔLR with *ampR* replaced by *specR* | Helper plasmid used for chromosomal integration | This study |
| pTn7A·xylS | pTn7·xylS with the gentamicin-resistance gene replaced by *ampR* | Intermediate; also the source of the R6Kγ origin + *ampR* fragment | This study |
| pTn7C·xylS | pTn7·xylS with *neoR* replaced by *cat* | Intermediate | This study |
| pTn7C·BCM | pTn7C·xylS with *xylS* replaced by the 288-nt barcode cassette (fixed barcode); *cat* | Intermediate | This study |
| pTn7CA·BCR | Barcode cassette with a 15-nt random barcode between the Tn7 arms; *cat* and *ampR*; R6Kγ | Barcode plasmid library used for chromosomal integration. The name denotes the *cat* + Amp marker combination | This study |
| pUX-BF13 | R6K origin; Tn7 transposase; *ampR* | Helper plasmid used for chromosomal integration | Kikuchi & Fukatsu (2014) Mol Ecol. 23, 1445 |
| pURR25-mCherry | pURR25 with *GFP* replaced by *mCherry* | Donor plasmid of the fluorescent protein | Modified from Kikuchi & Fukatsu (2014) Mol Ecol. 23, |
| pMW118 | Low-copy cloning vector; pSC101 origin; *ampR* | Cloning vector for the mCherry cassette | Nippon Gene Co., Ltd. |
| pTmCh-cat | pMW118 with the mCherry cassette | mCherry-expressing plasmid; PCR template for amplifying the mCherry cassette for chromosomal integration | This study |

**Table S3.**
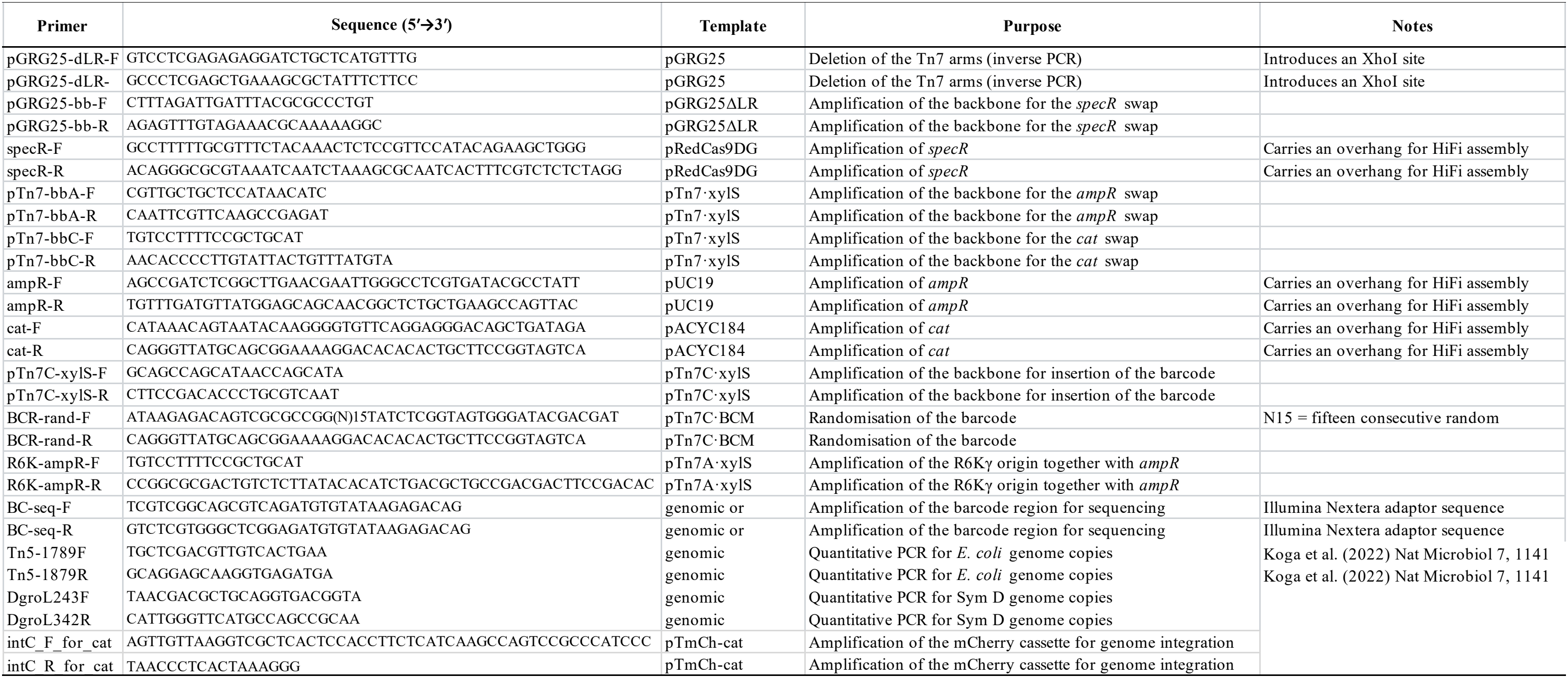
Primers used for construction of barcode integration system and bacterial quantification.

**Table S4.**
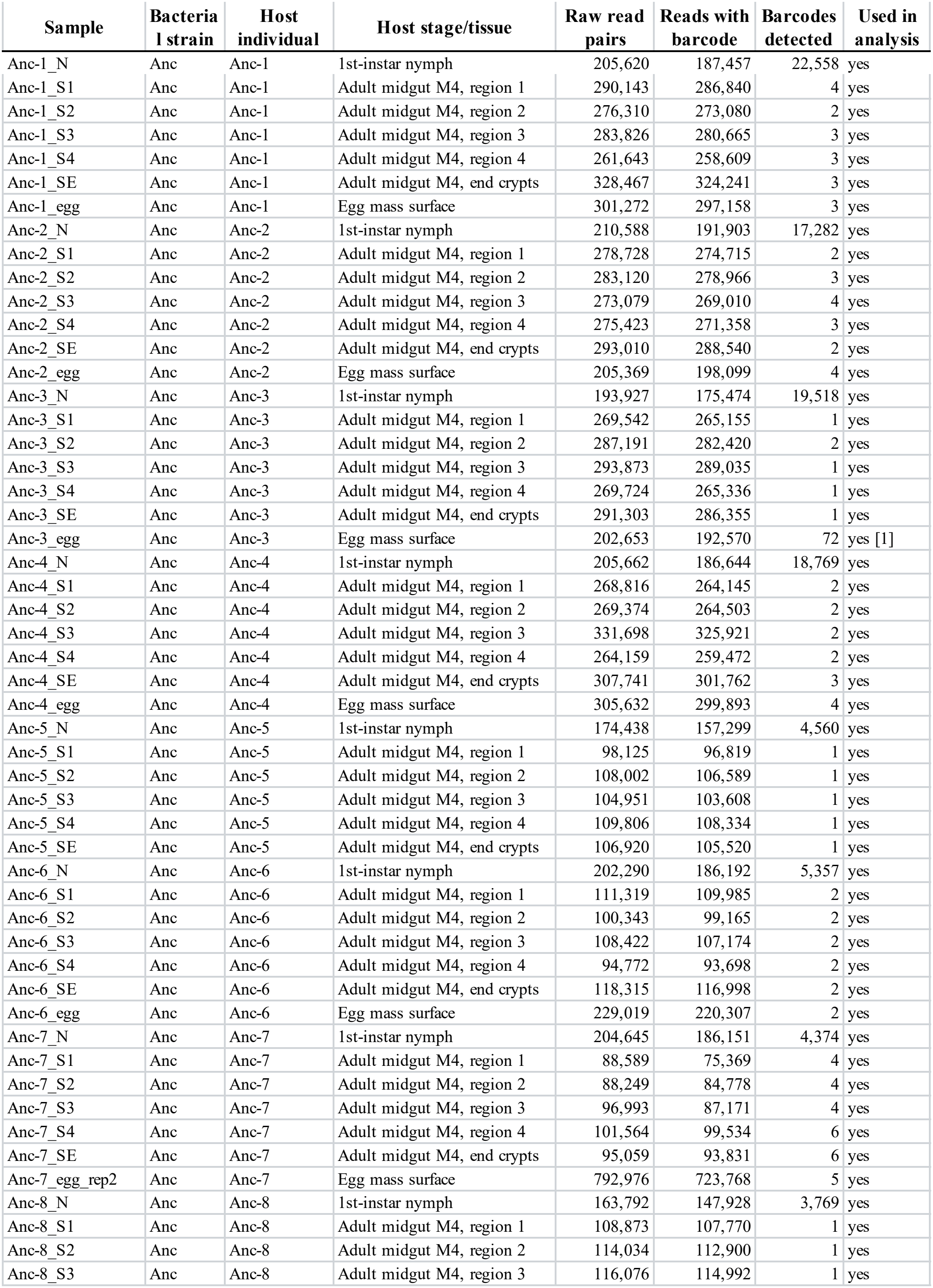
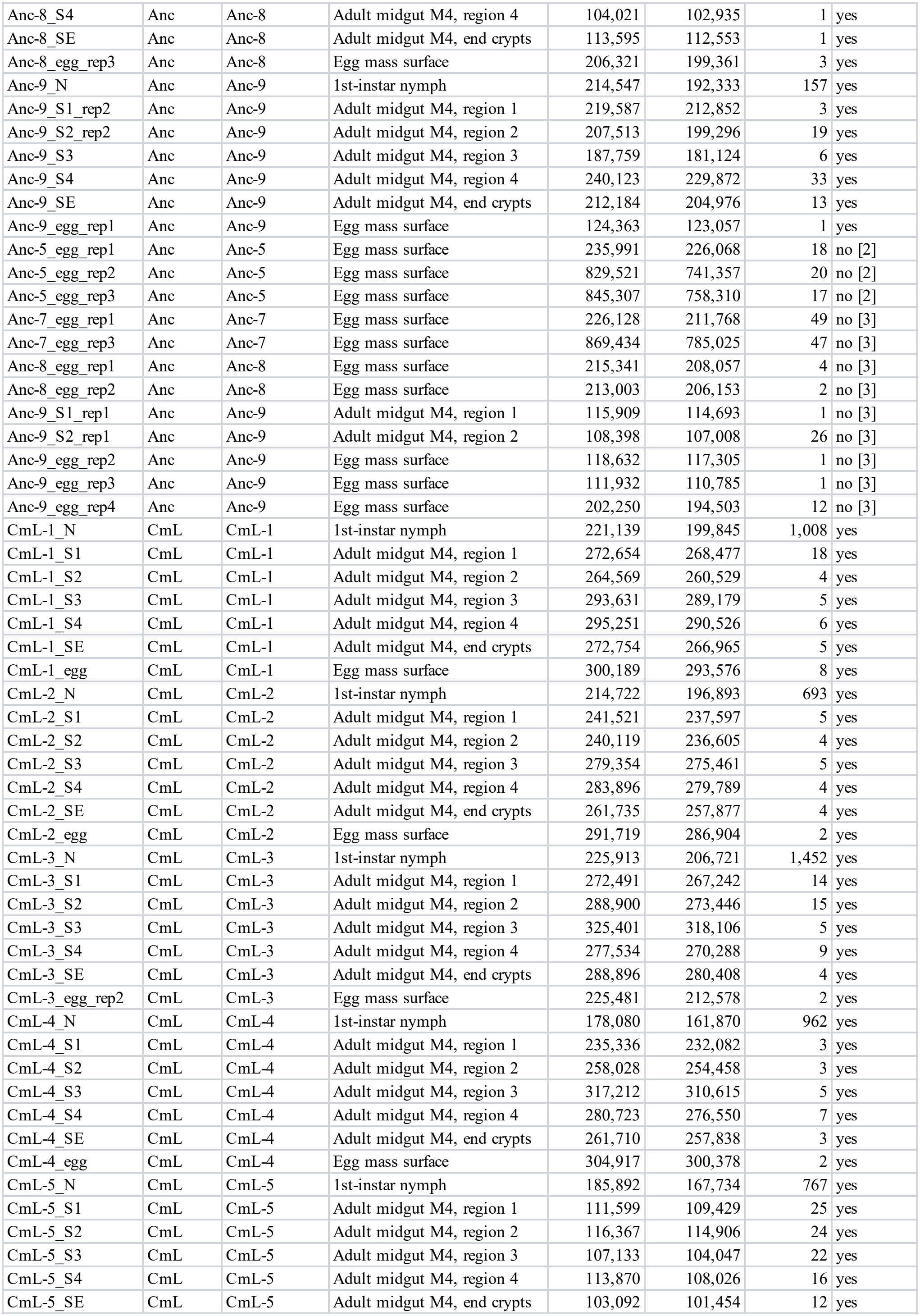
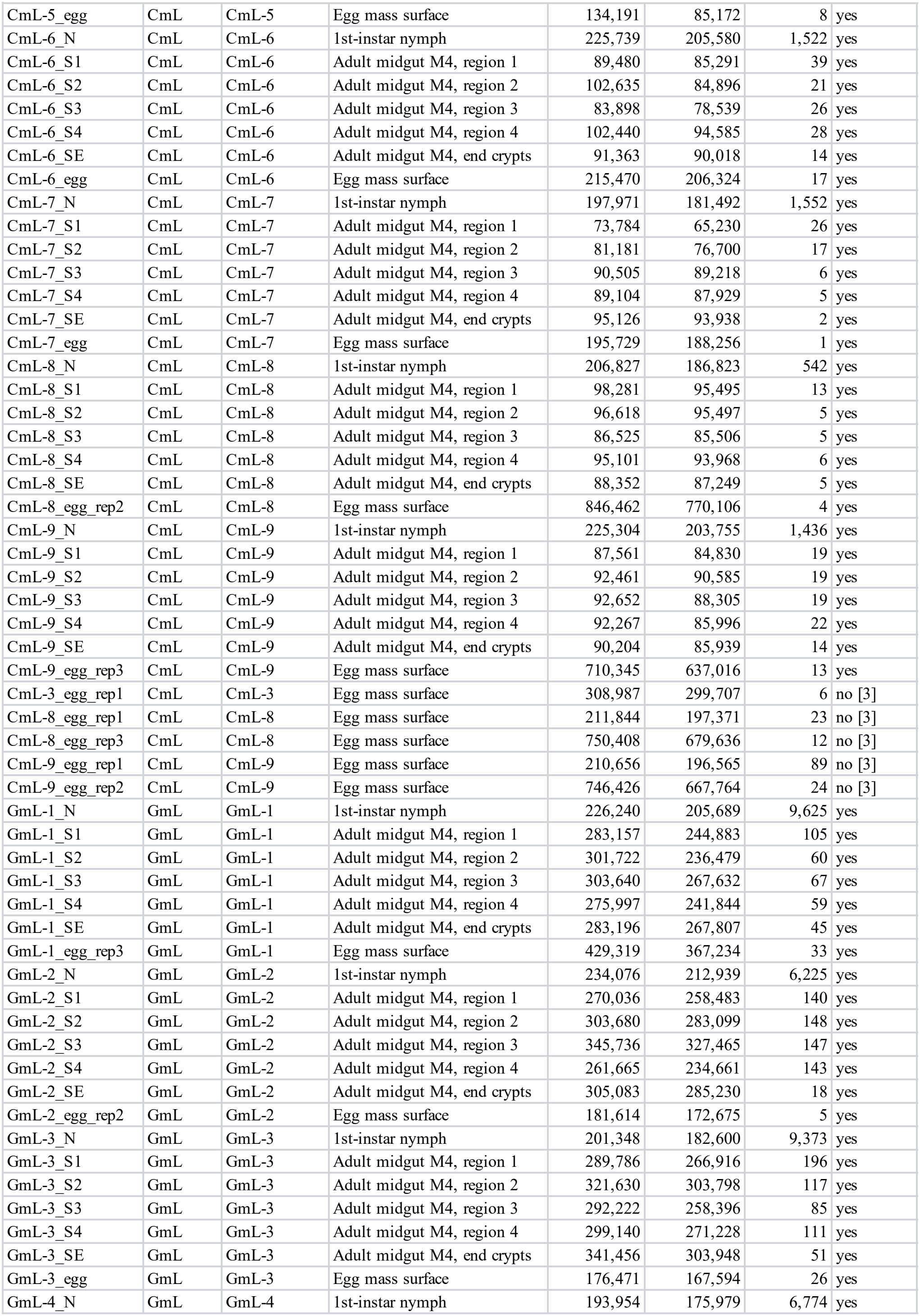
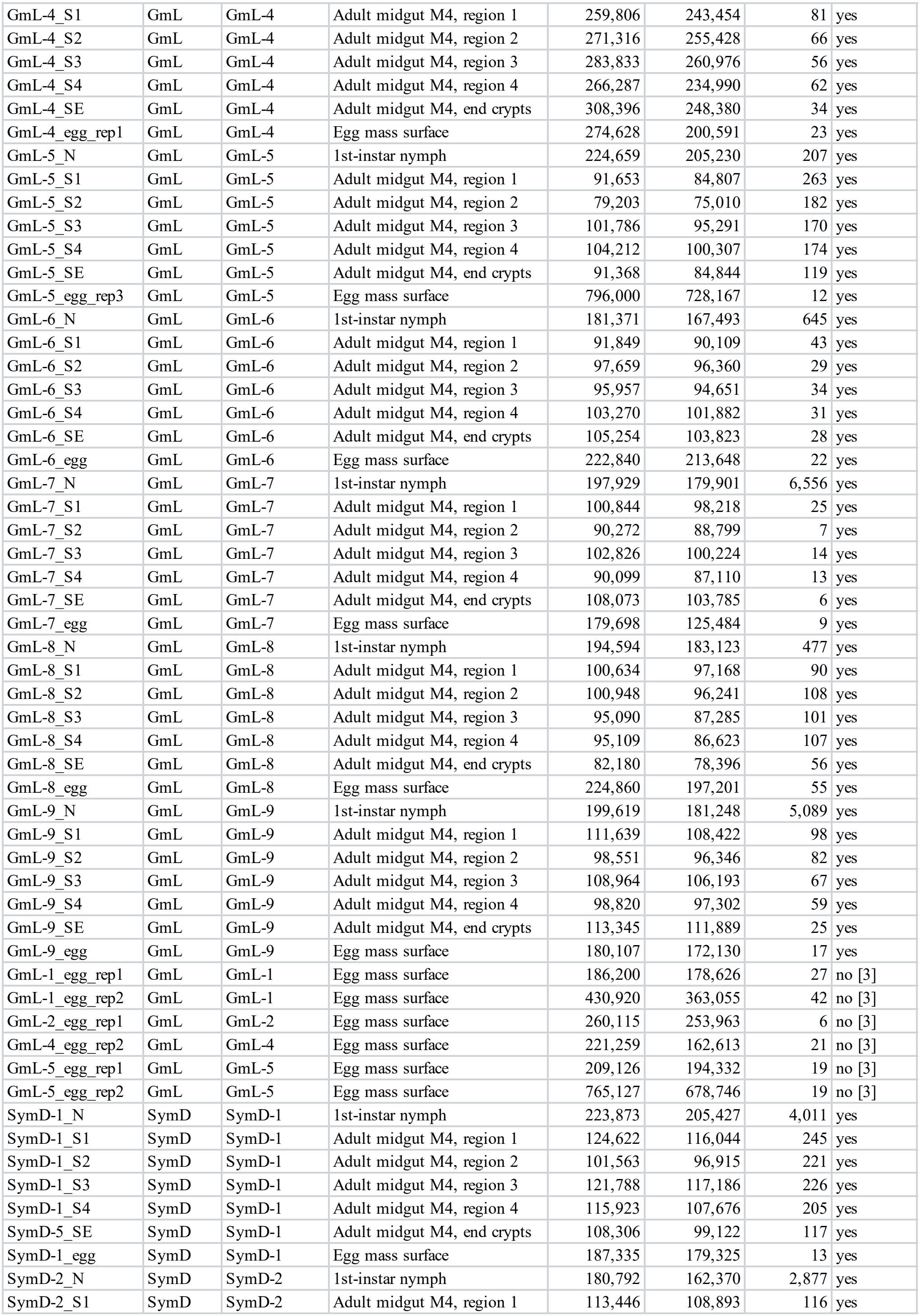
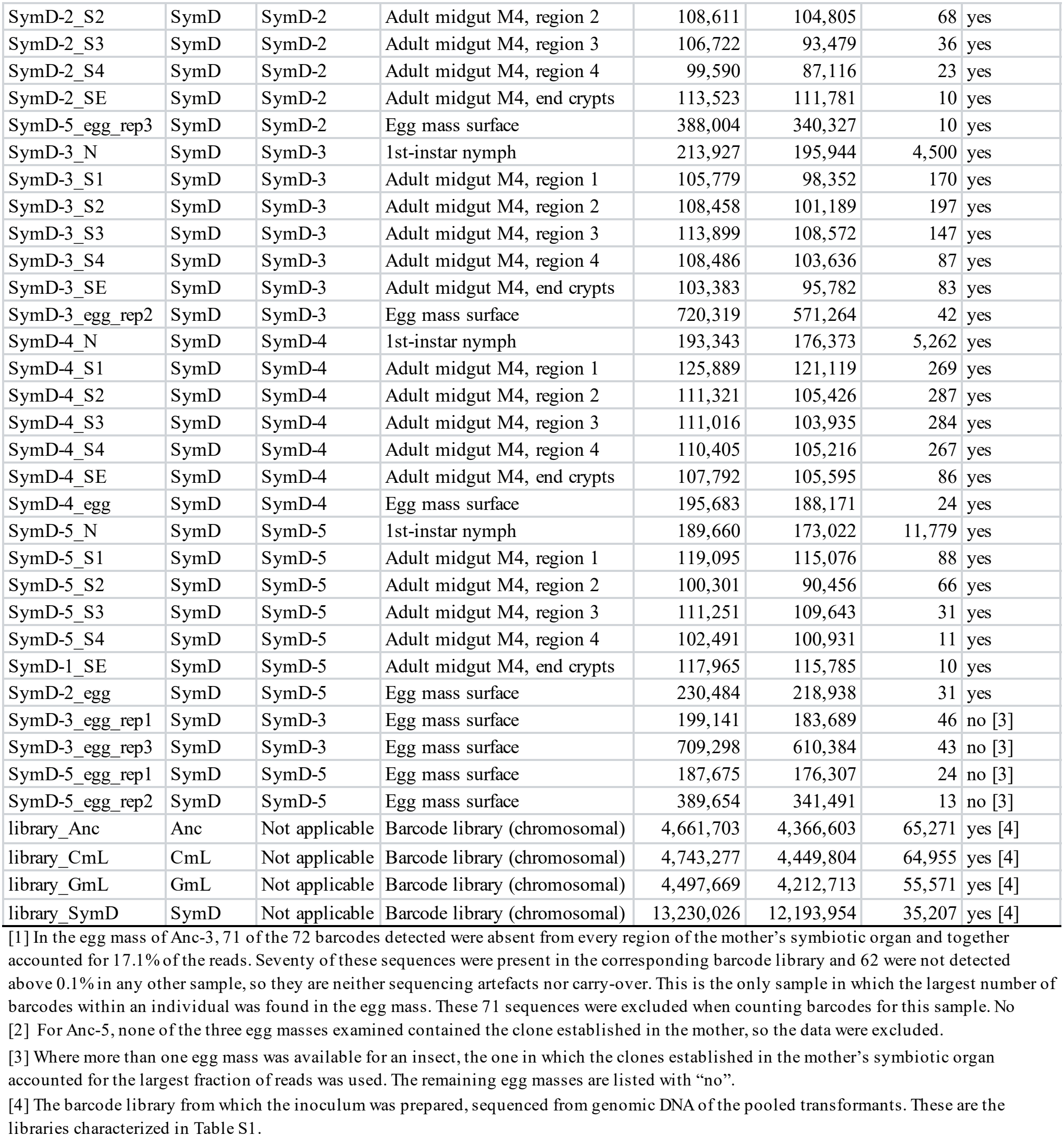
Sequencing read counts for each sample.

